# Delayed recovery of microscopic biodiversity compared to macroscopic biodiversity in restored seagrass meadow sediments

**DOI:** 10.64898/2026.12.15.771850

**Authors:** Katharina Kesy, Jana Schuster, Matteo Lattuada, Anne Brauer, Tadhg Ó Corcora, Eduardo Infantes, Maike Paul, Boris Schröder, Angela Stevenson, Esther Thomsen, Thorsten B. H. Reusch, Mia M. Bengtsson

**Affiliations:** Institute of Microbiology, University of Greifswald, Felix-Hausdorff-Str. 8, 17489 Greifswald, Germany; GEOMAR Helmhotz-Centre for Ocean Research Kiel, Marine Evolutionary Ecology, Wischhofstr. 1-3, 24148 Kiel, Germany; Plant Ecology, Institute of Ecology, Technische Universität Berlin, Rothenburgstr. 12, 12165 Berlin, Germany; Landscape Ecology and Environmental Systems Analysis, Institute of Geoecology, Technische Universität Braunschweig, Brunswick, Germany; Department of Biological and Environmental Sciences, Kristineberg, University of Gothenburg, Fiskebäckskil, 45178, Sweden; Department of Biology, Campus Tafira, University of Las Palmas de Gran Canaria, 35017, Las Palmas, Canary Islands, Spain; Leibniz University Hannover, Ludwig-Franzius-Institute of Hydraulic, Estuarine and Coastal Engineering, Nienburger Str. 4, 30167 Hannover, Germany; School of Biological and Marine Science, University of Plymouth, Plymouth, U.K; Institute of Marine Biotechnology, Greifswald, Germany

**Keywords:** *Zostera marina*, restoration, seagrass, ecosystem recovery, monitoring, microbiota, macrozoobenthos

## Abstract

Seagrass meadows are unique habitats and biodiversity hotspots, providing coastal protection and carbon sequestration potential worldwide. However, seagrass coverage is declining, and attempts to restore lost meadows have achieved variable results. A key goal of restoration efforts is the return of biodiversity and its associated ecosystem services. Microbial biodiversity, such as sediment bacteria, archaea and microbial eukaryotes, drive key ecosystem functions in nutrient transformation and biogeochemical cycles, yet are rarely considered in restoration projects, which have largely focused on macroscopic biodiversity. We followed the development of *Zostera marina* meadow sediment microbiota and macrozoobenthos composition 1-2, 3, 12, and 24 months after transplanting shoots at three newly planted and bare control sites in the German Baltic Sea. A reference restoration site on the Swedish West coast was additionally sampled for microbiota diversity 72 months after transplantation. Microbial community composition and diversity was assessed using 16S and 18S rRNA gene amplicon sequencing, further allowing prediction of microbial functional traits. Seagrass establishment was successful, but showed location-specific constrains. Sites reached shoot densities of 47% - 73% of donor meadow densities within 12-24 months. While macrozoobenthos richness and composition recovered up to 85% within 24 months, prokaryotic communities only recovered up to 28% in planted sediments and remained more similar to bare sediments than donor meadows; this pattern was corroborated even after 72 months at the Swedish site. Natural meadows featured higher abundances of clades comprising obligate anaerobe, potentially fermentative sugar-degrading heterotrophs and putative methanogens. This suggests that plant influence on sediment microbiota remains limited in a two- to six-year time frame despite dense seagrass establishment. Rather, microbial recovery is likely driven by the gradual accumulation of organic matter and detritus, suggesting that sediment microbial communities and their associated ecosystem functions may require longer recovery times than eelgrass shoot density and macrofaunal communities.

## Introduction

Seagrasses are a polyphyletic group of flowering plants belonging to the monocot order *Alismatales* (Olsen et al., 2016). The vast underwater meadows they form contribute to an enhancement in faunal biodiversity by providing habitat to various economically and ecologically important species (Barbier et al., 2011; Duffy, 2006). By trapping allochthonous particulate organic matter (OM) via enhanced sedimentation, and the burial of autochthonous OM resulting from the high productivity in these systems (Gomis et al., 2025), seagrass habitats also contribute to the carbon sequestration potential of marine sediments (Duarte et al., 2013; Stevenson et al., 2023; Widdows et al., 2008).

In the past century, an estimated 30% of global seagrass cover has been lost, a trend that is continuing to accelerate in various bioregions (Dunic et al., 2021; Orth et al., 2006; Waycott et al., 2009). A substantial increase in seagrass research over the past few decades has heightened the visibility of seagrass ecosystems among the public, policymakers, and non-governmental organisations, leading to a rise in conservation and restoration efforts (Orth & Heck, 2023). In general, successful restoration is considered as establishing long-term ecosystem stability and return of ecosystem functions (Orth et al., 2020), however, these functions can be difficult to be a) measured and b) evaluated. Success in seagrass restoration is usually measured as long-term survival (>5 years) of re-planted meadows, evaluated by counting shoot densities or area coverage. However, seagrass exhibits great phenotypic plasticity, and its morphology, shoot densities, and growth dynamics often depend on location-specific factors (Duffy et al., 2022; Paul & De Los Santos, 2019; Ruiz-Reynés et al., 2023), making simple meadow metrics suboptimal for evaluating restoration outcomes. Return of ecosystem function is often only measured as macrofauna diversity recovery, taking these metrics as a basic proxy for a functioning seagrass meadow (Fonseca et al., 1998; Moksnes et al., 2021; Short et al., 2000; Van Katwijk et al., 2016). Recovery of biodiversity typical for adjacent natural seagrass meadows was observed between 2 and 5 years after replanting (e.g. Gagnon et al., 2023; McSkimming et al., 2016). More recently, microorganisms have gained larger focus in seagrass restoration studies (Boulenger et al., 2025; Conte et al., 2021; Graham et al., 2024) as they can enhance nutrient uptake, detoxification of sulphides, and plant performance (Crump et al., 2018; Martin et al., 2020; Tarquinio et al., 2018). The latter being able to directly help in shoot establishment (Zhou et al., 2024). At an ecosystem scale, sediment microbial communities differ between sites within seagrass meadows and unvegetated areas (Ettinger et al., 2017; James et al., 2006; Sun et al., 2020; Zheng et al., 2019), suggesting that seagrass meadow sediments provide different ecological niches for microorganisms, making them prospective indicators for natural meadow conditions. First studies suggest that microbial communities in re-planted meadows change towards natural meadow’s assemblages within 1 to 4 years after restoration, and thus recovering faster than those of macrozoobenthos. (Bourque et al., 2015; Sfriso et al., 2025; Xu et al., 2025). Given this, they might be more suitable to indicate restoration success, as microorganisms are fast in responding to changes in environmental conditions due to their metabolic versatility and short generation times (Falkowski et al., 2008). Such alternative indicators are especially important for regions with low biodiversity, e.g. the Baltic Sea, that experience a limited species pool for macrofaunal recolonization. Here, we present results of three eelgrass (*Zostera marina*) restoration efforts along the German coastline of the southwestern Baltic Sea. We monitored eelgrass shoot density development, diversity and community composition of the sediment microbiota (*Bacteria*, *Archaea*) and eukaryotes based on environmental DNA sampling (eDNA), as well as of macrozoobenthos over 2 years. We expected that microbial communities would converge towards natural meadow conditions over the 2-year monitoring period, followed by the macrozoobenthos community. Through simultaneously following the temporal development of the donor meadow, the planted meadows, and bare sediments, we aimed to identify microbial indicators for successful below-ground eelgrass meadow establishment. To provide additional context on longer-term microbial community trajectories beyond the two-year monitoring period, we also analysed sediment eDNA communities from an independently restored eelgrass meadow on the Swedish west coast that had been restored six years earlier.

## Material & Methods

### Site description and eelgrass restoration

Three restorations were conducted along the western German Baltic Sea coast. In May/June 2021, eelgrass shoots were transplanted from a healthy meadow in the Kiel Fjord (“Kiel Donor”; 54.346°N, 10.154°E, ∼2 m water depth) to a nearby site (∼0.5 km; “Kiel Planted”; 54.349°N, 10.150°E, ∼1.5-2 m water depth) and to a second location in the Schlei estuary close to Maasholm (∼40 km; “Maasholm Planted”; 54.687°N, 10.007°E, ∼1.5-2 m water depth; Fig. 1a). Additional site and restoration design information can be found in the Supplementary Methods (SM1).

**Figure 1:**
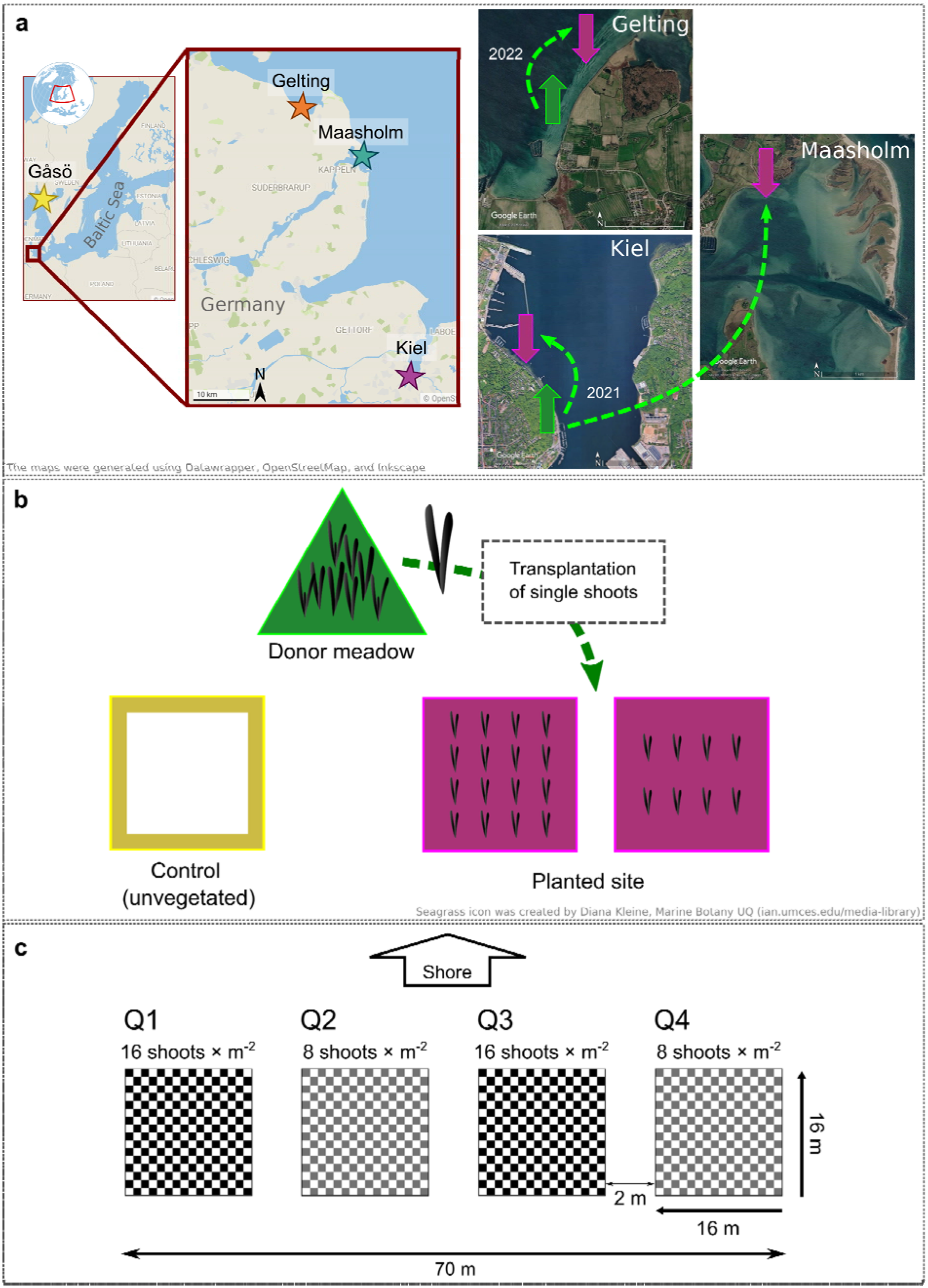
a) Map of the western German Baltic Sea coast with re-planted (magenta) and donor sites (green) as well as an additional Swedish site (Gåsö). Dashed arrows indicate transplantation events. b) Schematic of the restoration trial using the single shoot method, which are taken from a healthy natural meadow (donor site) and transplanted to a designated restoration site (planted). Unvegetated sediment serves as a control site (control; for more details on samples refer to Table S1). c) Restoration design showing the 16×16 m quadrats planted in a chequerboard pattern and the number of shoots planted in every other m².

The third restoration was conducted in May 2022 in Gelting Bay (“Gelting Planted”; 54.768°N, 9.884°E, ∼1.5 m water depth), using donor material from a nearby natural meadow (∼0.5 km; “Gelting Donor”; 54.767°N, 9.877°E, ∼2 m water depth; Fig. 1a).

At each location, eelgrass was transplanted using the single shoot method (Orth et al., 1999) without anchors (Fig. 1b, SM2). Two planting densities were tested, eight shoots and sixteen shoots×m². Areas ten metres away from the restoration sites were designated as bare sediment control sites (Fig. 1c). Shoot (defined as ramet) densities were counted monthly (first four months), and subsequently yearly for two more years in 20×20 cm areas haphazardly placed in each quadrat (N=3; O’Corcora et al., 2025).

### Sediment sampling for eDNA and macrozoobenthos analysis

To analyse the development of all sediment biota in response to the transplantation process, samples were taken on the day of transplantation (time point t0) at the donor site (“*donor*”), from the designated restoration sites (“*planted*”) as a baseline before transplantation, and from the nearby (∼10 m) unvegetated sediments (“*control*”; Fig. 1a). Prokaryotic and eukaryotic communities were sampled via environmental DNA (eDNA) and sequencing of the 16S or 18S rRNA gene, as well as counting of macrozoobenthos specimen. Identifying eukaryotes via sequencing of the 18S rRNA gene allows for a broader spectrum of organisms to be captured within the domain *Eukarya*, but in contrast to classical identification of macrozoobenthos lacks specificity and quantification.

In Kiel and Maasholm, sediments from all sites were sampled 1 (eDNA) or 2 (macrozoobenthos), 3, 12, and 24 months after transplantation. For Gelting, only time points 0 and 12 months were sampled.

Sediments were sampled by scuba divers using acrylic glass tubes as sediment corers (Length 20 cm, Ø 10 cm; SM2). A maximum of 15 cm of sediment were cored, kept on ice and transported to the laboratory. There, sediments were mixed, and a sub-sample of 2 mL was transferred into 10 mL DNA conservation buffer (6.16 M (NH_4_)_2_SO_4_, 0.025 M EDTA, 0.025 M sodium citrate) for eDNA analysis. Sediments were processed within 8 h of sampling and the conserved samples were stored at 4°C until DNA extraction (<6 months). The remaining sediment was stored at −30°C until further analysis of macrozoobenthos diversity.

Additionally, a location at the Swedish West coast (Gåsö; 58.233°N, 11.400°E), which had been re-planted in 2015 and 2019 using a similar restoration design was sampled for eDNA analysis in July 2021 (SM2) to gain insight into the long-term development (for details on the Swedish restoration site see Gagnon et al., 2023). Analyses of the Gåsö samples were restricted to qualitative comparisons of community composition rather than direct temporal comparisons with the German sites.

### Macrozoobenthos identification

Sediment samples were defrosted, weighed, and sieved through a 1 mm mesh. Specimens (>1 mm) were counted and identified using a stereo microscope to different taxonomic levels, depending on factors such as sample preservation quality and observer-related biases. To ensure comparability of data across locations and sampling time points, while gaining the maximum possible insight, taxa were summarized to their lowest common taxonomic level (Table S2). This taxonomic aggregation allowed for direct comparison between Kiel and Maasholm across all time points.

Taxa identified at Gelting showed substantially higher dissimilarity, making it impractical to summarize all three locations using common taxonomic resolution without losing a considerable amount of information. Therefore, Gelting was analysed separately using a slightly different taxa aggregation (Table S2).

### DNA isolation, sequencing, and sequence processing for eDNA analysis

DNA was extracted using the DNeasy PowerSoil Pro Kit (Qiagen, Hilden, Germany) (SM3). Composition of communities was determined with Illumina amplicon sequencing, using the 16S rRNA gene primer pair 515YF (5’-GTGYCAGCMGCCGCGGTAA-3’) and B806R (5’-GGACTACNVGGGTWTCTAAT-3’; Walters et al., 2015) for the prokaryotic, and the 18S rRNA gene primer pair 1183F (5’-AATTTGACTCAACRCGGG-3’) and 1443R (5’-GRGCATCACAGACCTG-3’; Hadziavdic et al., 2014; Ray et al., 2016) for the eukaryotic communities. Library preparation and paired-end sequencing was conducted by a sequencing service provider (LGC Genomics, Berlin, Germany) on a MiSeq and V3 chemistry kit.

Raw reads were quality filtered and processed using the DADA2-pipeline (Callahan et al., 2016) separated by sequencing jobs (SM3), and clustered into Amplicon Sequence Variants (ASVs). ASVs were classified using crest4 (Lanzén et al., 2012) against the crest4 custom build-in database ‘silvamod138’, which is based on the SILVA NR SSU Ref v. 138 (Quast et al., 2013; Yilmaz et al., 2014) and the PR2 v. 4.13 databases (Guillou et al., 2013).

ASVs classified as Chloroplasts, Mitochondria, or unclassified ASVs were removed from the 16S dataset prior to further analysis. Unclassified sequences, and eelgrass reads (*Embryophyta*) were removed from the 18S dataset. Samples with ≤ 4,800 (16S) and ≤ 1,000 (18S) reads were excluded from further analysis, as well as one 16S outlier sample. Relative abundances (%) were calculated and used throughout unless otherwise stated.

### Data analysis

#### Shoot density development

To assess whether initial planting density influenced restoration trajectories, shoot density data were analysed using a linear mixed-effects model (lme4; Bates et al., 2015). Density was log10-transformed after adding one to reduce right-skewness and improve model assumptions. Time-since-transplantation (months), initial planting density, site, location, and all interactions among these variables were included as fixed effects. Quadrat identity nested within planted site was included as a random intercept to account for repeated measurements. The model was fitted using restricted maximum likelihood (REML), and statistical significance of fixed effects was assessed using Satterthwaite’s approximation for degrees of freedom (Kuznetsova et al., 2017). Model assumptions were evaluated through visual inspection of residual and quantile-quantile plots and by simulation-based residual diagnostics implemented in DHARMa (Hartig et al., 2026; SM4).

### Biodiversity analysis

Macrozoobenthos taxa counts and ASV abundances resulting from eDNA analysis were subjected to the same analyses of alpha and beta diversity in order to ensure comparability (SM5).

Taxa richness and evenness of the macrozoobenthos community were calculated for Kiel and Maasholm, whereas Gelting lacked a sufficient number of samples and time points to allow the detection of site-specific trends. Beta diversity (Bray-Curtis dissimilarity) was calculated and differences in community composition among sites and sampling time points was tested using a PERMANOVA.

Mean ASV richness and evenness were calculated on the rarefied (100×) read-based datasets (Zha et al., 2016). The influence of ‘site’ and ‘time’ on the eDNA data were tested with PERMANOVA for each location separately, as we observed a strong location effect (Fig. S1). Sample quadrats were used as strata in a time series permutation scheme. For pairwise comparisons including the planted sites (global and pairwise tests), time point t0 was excluded. Contribution of variables to explaining variation in community composition was calculated using the ‘varpart’-function (Oksanen et al., 2025). Homogeneity of multivariate dispersion (dispersion effect) was tested with the PERMDISP-routine.

Euclidean distance (*d*) of each group’s centroid (time×site) towards the respective centroid of the donor samples of the same time point for Kiel were calculated to compare recolonization trajectories between the eDNA and the macrozoobenthos datasets. Distances were plotted against time-since-transplantation, and the trend was modelled using a linear model (‘lm’-function). Differences in recovery speed were estimated as 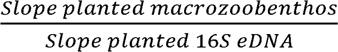 The mean group dispersion of all Kiel donor meadow samples was used as a reference for variability among a natural meadow. Percentage recovery for Kiel was calculated as

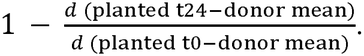

A differential abundance analysis was run on the read-based eDNA datasets. To account for the shoot density development, only the 12- and 24-month samples from the planted sites were included along all samples from the control and donor sites. Site was included in the fixed formula with location as a covariate, and set as the grouping variable for structural zero determination and pairwise comparisons. Comparisons were run on order, class, and kingdom-level for prokaryotes and on order and family-level for eukaryotes.

We further tested the correlation between Prokaryotes and eelgrass presence by calculating Pearson’s correlation coefficients between the Hellinger transformed abundances of prokaryotic orders with *Zosteraceae* abundances.

A metabolic pathway prediction based on fully sequenced genomes of closest relatives was performed for the 16S eDNA using the PAPRICA-pipeline (Bowman & Ducklow, 2015). Rare ASVs were filtered out (<3 times in 10% of the samples), and PAPRICA was run for *Bacteria* and *Archaea*, and differentially abundant pathways were calculated as described above for ASVs. Pathway ontologies were added manually based on the MetaCyc database (Caspi et al., 2020) and filtered for degradation pathways.

All data analyses were conducted in R version 4.2.3 (R Core Team, 2023) using the packages phyloseq (McMurdie & Holmes, 2013), speedyseq (McLaren, 2021), vegan (Oksanen et al., 2025), microbiome (Lahti & Shetty, 2012), reshape2 (Wickham, 2007), DECIPHER (Wright, 2016), ANCOMBC (Lin & Peddada, 2020), and ggplot2 (Wickham, 2016).

## Results

### Development of shoot densities

Eelgrass transplantation led to sustained increases in shoot density (mean ± SD) within two years (O’Corcora et al., 2025). Density increased significantly with time across planted sites (time: β = 0.052 ± 0.008 SE, t = 6.58, p < 0.001, Table S3). However, density trajectories differed among planted sites, with Kiel exhibiting significantly higher densities than Gelting (β = 0.484 ± 0.142 SE, p = 0.001, Table S3), while Maasholm showed significantly lower densities (β = −0.512 ± 0.135 SE, p < 0.001, Table S3; Fig. 2). At the Kiel planted site, mean densities increased rapidly from 18.6 ± 8.0 shoots×m^−2^ at t1 to 61.7 ± 20.2 at t3. By t12, densities had reached 257.0 ± 72.0 shoots×m^−2^, approaching those of the Kiel donor meadow (363 ± 68 shoots×m^−2^), and remained stable through to t24 (288 ± 81 shoots×m^−2^). In contrast, density development at the Maasholm planted site was slower and more heterogeneous. Mean densities increased from 4.3 ± 2.5 shoots×m^−2^ at t1 to 10.2 ± 9.9 shoots×m^−2^ at t3, and further to 22.4 ± 13.8 shoots×m^−2^ at t12. By t24, densities had increased markedly to 110 ± 124 shoots×m^−2^, yet variability among quadrats remained high. Planting at Gelting also resulted in successful eelgrass establishment. Densities averaged 275 ± 90 shoots×m^−2^ at t24, overlapping with the values in the lower range of the donor meadow densities (417 ± 78 shoots×m^−2^). Across all locations, donor meadows consistently showed higher and less variable densities than the planted sites, serving as stable reference conditions. Initial planting density had no detectable effect on shoot development rate, as density trajectories did not differ significantly between the initial planting densities (time × planting density: β = −0.006 ± 0.011 SE, t = −0.55, p = 0.58). This relationship was consistent across planted sites (all three-way interactions p > 0.86, Table S3), indicating that shoot density development was largely independent of the initial planting density during the 24-month monitoring period.

**Figure 2:**
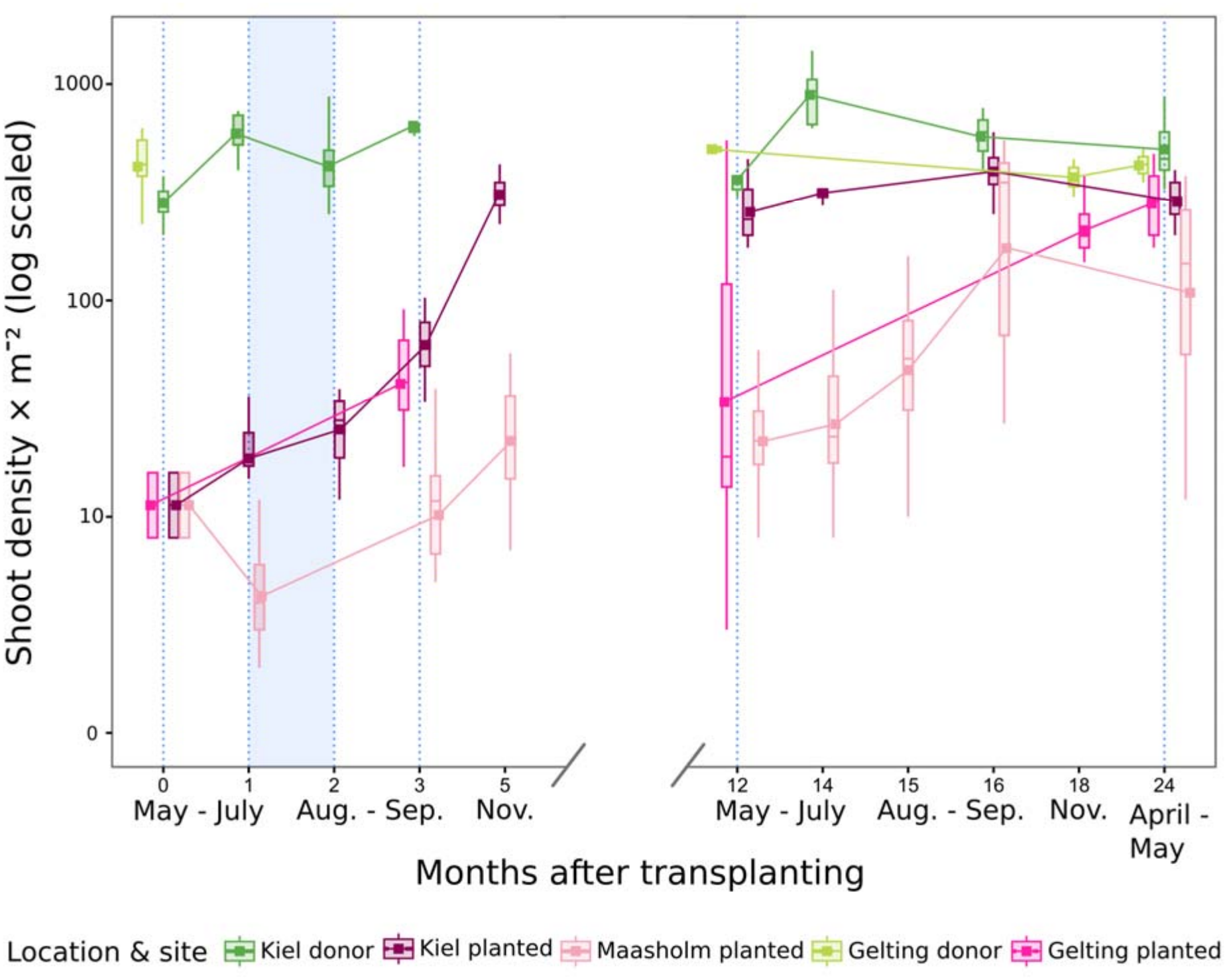
Log10-transformed eelgrass (Z. marina) shoot densities over time at planted and donor sites. Boxplots show variability across sampled sites, while points and lines represent mean densities per location and site. Vertical dashed lines indicate full sampling time points (0, 3, 12, and 24 months after transplantation), and shading indicates time points for eDNA (1) and macrozoobenthos (2). Kiel and Maasholm were planted in 2021 and sampled at all time points, Gelting was planted in 2022 and sampled only at t0 and t12. Plots with different initial shoot densities at planting are not displayed separately.

### Development of sediment communities (eDNA and macrozoobenthos) after seagrass transplantation

#### Alpha diversity

Taxa richness of macrozoobenthos in the donor meadow in Kiel showed a near-linear increase over the monitoring period. At the Kiel planted site, richness at t0 was comparable to the control (*p* = 1, Table S4a) but increased significantly until t12 (*p* < 0.001). In contrast, controls exhibited significantly lower richness than the donor meadows at t3 (*p* = 0.013), although richness increased over time and converged with the other sites at t12 (*p* = 1). Although taxa richness did not differ significantly among the three treatments two years after restoration, it appeared highest at the control site and lowest at the donor site (Fig. 3a). Moreover, mean evenness revealed site-specific dominance patterns that resulted in visible, but due to outliers, non-significant differences among sites (Table S4a). In Kiel, the planted site showed the highest evenness during the first three months (Fig. 3b), whereas evenness declined due to the dominance of polychaetes and *Mytilus* sp. (Fig. S2). At t3, elevated abundances of *Mytilus* sp. suggest a larval dispersal event.

**Figure 3:**
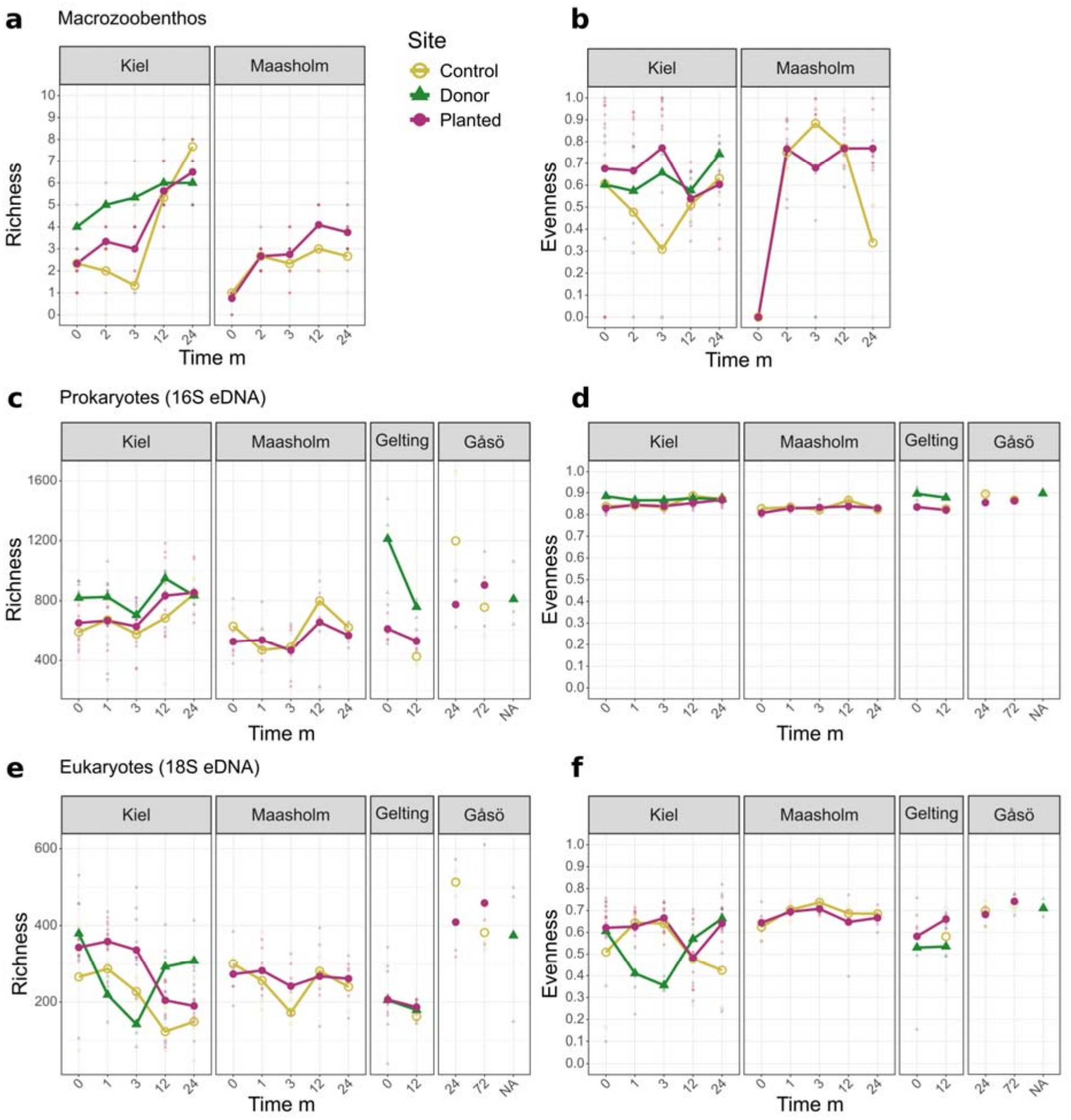
Richness (left) and evenness (right) of macrozoobenthos (a-b), prokaryotic- (16S eDNA, c-d), and eukaryotic (18S eDNA, e-f) sediment communities at time-after-transplantation. 16S and 18S datasets were rarefied to the same library sizes before calculation. Gåsö samples are displayed separately, as there was no continuous sampling scheme, and time-after-transplantation is not applicable to the donor site samples.

Taxa richness in Maasholm was significantly lower than at Kiel (*p* < 0.001, Table S4a). In Maasholm, planted and control exhibit a similar richness that changed over time (site *p* = 0.087, time *p* < 0.001). The planted site increased significantly over the monitoring period (*p* = 0.01), whereas the control showed a visible but non-significant increase (Fig. 3a).

Sediments at the planted site in Maasholm were initially dominated by polychaetes at t0, but became more evenly distributed as additional taxa colonized the site at t2. Consequently, evenness differed significantly between the time points while remaining similar across the planted and the control site (site *p* = 0.092, time *p* < 0.001; Fig. 3b).

Prokaryotic (16S eDNA) richness and evenness differed significantly between locations, sites, and time (*p* ≤ 002), but did not show a consistent pattern (Fig. 3c-d, Table S4b-e). Overall, time-after-transplantation was the main driver of changes in alpha diversity, including the donor site. In Gelting, richness and evenness were significantly higher in the donor site (*p* ≤ 0.03), whereas in Gåsö, only evenness differed between sites (*p* = 0.002). Evenness was generally high (0.85 ± 0.03), but on a broader taxonomic level, sediment communities were dominated (mean ± SD) by *Desulfobacterales* (21.9% ± 4.3%), followed by *Pirellulales* (8.4% ± 2.2%), unclassified *Gammaproteobacteria* (7.3% ± 2.1%), and *Chromatiales* (6.3% ± 1.2%; Fig. S3). Eukaryotic (18S eDNA) richness differed significantly between locations and time (*p* ≤ 0.001), and evenness between locations (*p* ≤ 0.001; Table S4f-h). While richness at the donor site in Kiel showed a drop at t3, it continuously declined in the control and planted site until t12 (*p* ≤ 0.02), and did not show a clear trend at the other locations (Fig. 3e-f). In Gåsö, no tested variable was significant (*p* = 0.07). Evenness was generally lower in the eukaryotic eDNA dataset (0.62 ± 0.14), as communities were strongly dominated by *Bacillariophyta* (33.3% ± 14.3%), *Polychaeta* (10.9% ± 14.1%), and *Ostracoda* (9.4% ± 6.8%; Fig. S3b-c).

### Community composition and beta diversity

#### Macrozoobenthos diversity

Macrozoobenthos communities in Maasholm were dominated by polychaetes, whereas Kiel communities supported a higher abundance of bivalves and gastropods (Fig. S2). Community composition at Kiel was similar between the planted and control sites, both differed significantly from the donor meadow at t0 (Fig. 4). Community composition differed mainly across time (28%), but also displayed a smaller site effect (5%; *p* ≤ 0.001, Table S5). However, there was a dispersion effect (*p* < 0.001, Table S5a) stemming from high variability at the planted site across time (Fig. 4). The Kiel planted site had a different community composition as the donor meadow at t2 and t3, but became more similar at later time points (*p* = 0.003 – 0.205; Table S5a), whereas the control and planted sites were similar throughout (*p* = 0.221 – 0.734, Table S5a).

**Figure 4:**
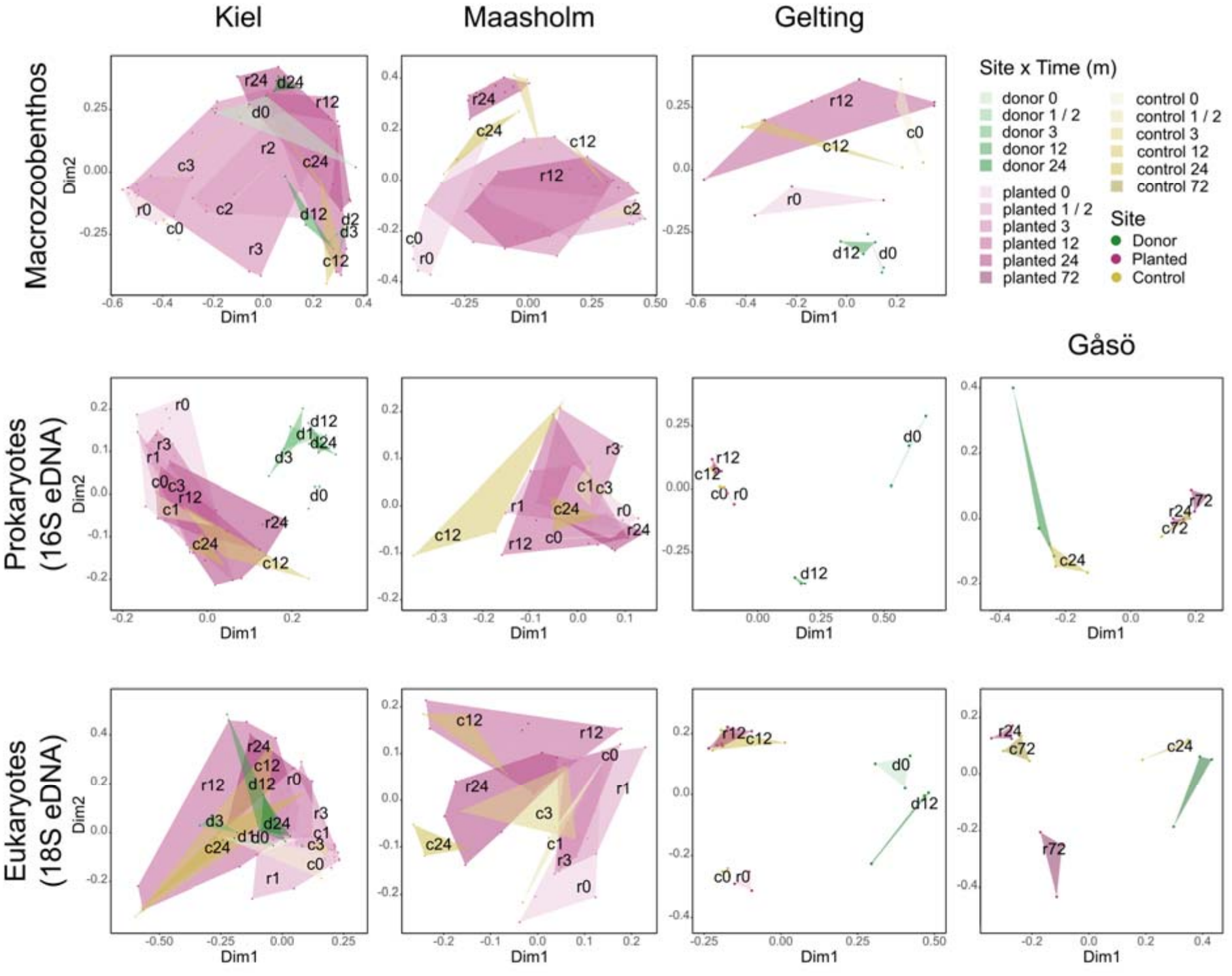
PCoAs of sediment communities based on Bray-Curtis dissimilarities at the different restoration locations and sites over time. Replicates are connected via coloured polygons, where colours indicate site, and shading time-after-transplantation (months). Note that the eDNA was sampled after one, the macrozoobenthos after two months (1/2).

In Maasholm, macroozoobenthos communities also varied across time, but remained similar between the planted and the control site (time = 45%, *p* ≤ 0.001; site = 1%, *p* = 0.113). Community dispersion varied in the planted site (*p* ≤ 0.008), whereas it was more similar in the control (*p* = 0.454). Community composition in Gelting was not different for any sites or time points (*p* ≥ 0.1), except for the planted and donor site at t12 (*p* = 0.012).

#### Prokaryotic and eukaryotic diversity based on eDNA

In Kiel, site and time significantly explained variation in prokaryotic community composition (*p* ≤ 0.009), but site explained a higher proportion in the contrasts *donor-control* and *donor-planted* (28.7% and 20.3%) than in the comparison *planted-control* (1.7%). The latter result is likely due to a dispersion effect between the samples (*p* = 0.008) and not a true site difference (Fig. 4, Table S5b).

In Maasholm, prokaryotic communities from the planted and control site also did not differ significantly (*p* = 0.319). Time was significant (4.4%, *p* = 0.001), although probably also due to a dispersion effect (*p* = 0.02). In Gelting, both site and time explained a significant proportion of variability in sediment community composition overall (site = 43.5%, *p* = 0.001; time = 10.1%, *p* = 0.003; no pairwise comparisons). In Gåsö, all sites differed significantly from each other (*p* ≤ 0.04).

Generally, eukaryotic (18S) communities tended to be more similar between the different sites than prokaryotic communities, although this was location-dependent. In Kiel, donor meadows differed significantly from those of the planted and control sediments (*p* = 0.001 and *p* = 0.035, Table S5c). However, in both comparisons the main proportion of variation remained unexplained (92.1%). Since the variability of the planted sediments was higher than those from the donor sediments (*p* = 0.02) a site effect is unlikely (Fig. 4).

In Maasholm, communities did not differ between planted and control sediments, and only time was significant (*p* = 0.001; Fig. 4), while in Gelting, site was the significant factor (50.8%, *p* = 0.03; Fig. 4). Again, in Gåsö, all sites differed significantly (*p* ≤ 0.05; Fig. 4).

#### Differences in recovery trajectories

While overall community distance from natural meadows was higher for the macrozoobenthos, their communities in the Kiel planted site showed a significantly, 17.5x faster (Welch’s T-test, *p* = 0.04), trajectory towards natural variability (slope = −0.0158) than the prokaryotic communities (slope = −0.0009; Fig. 5a-b), and a 3x larger recovery towards natural communities (84.5% vs. 27.7%). There were no significant differences between the slope of the eukaryotic eDNA communities (slope = −0.0122), likely due to a higher standard error (Fig. 5c).

**Figure 5:**
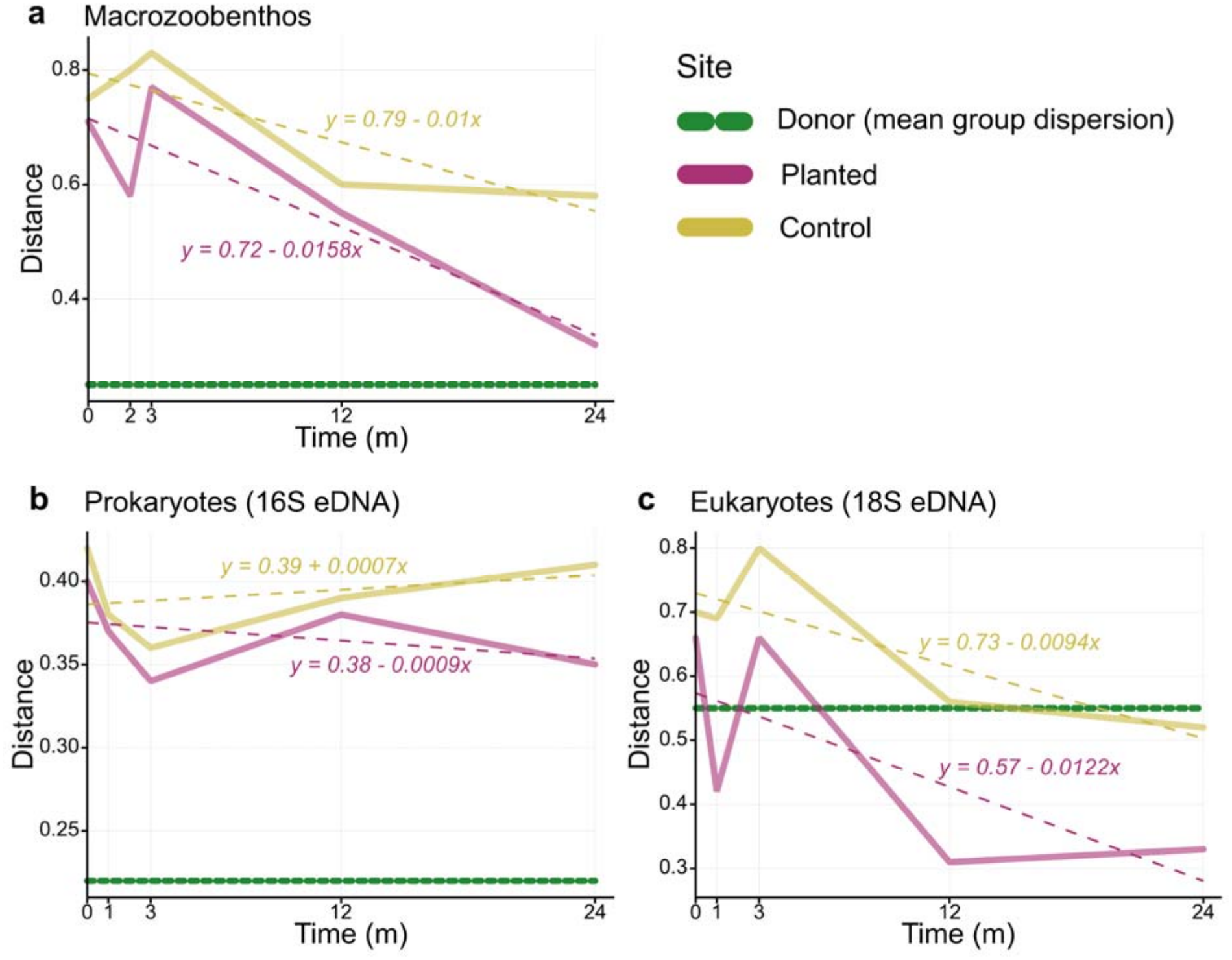
Successive distance of centroids of planted or control samples in Kiel per time-after-transplantation (months) to their respective donor centroids. Centroids are based on PCoA ordination for a) macrozoobenthos, b) prokaryote eDNA (16S), c) eukaryote eDNA (18S). Dashed lines show the linear trend line with their respective equation. The green dashed lines give the mean group dispersion of the donor samples over all time points as a baseline for natural variability.

### Differentially abundant prokaryotic taxa (eDNA), inferred pathways and correlation with *Z. marina* eDNA

The domain *Archaea* was significantly more abundant in the donor sediments than in the planted or control sediments (*p* ≤ 0.001, log fold change [LFC] = 1.6 and 1.2). On order level, 60 were significantly more abundant in the donor sediments and 15 had significantly lower numbers compared to the planted sediments. Seventy-five were significantly more abundant, and 13 orders were less abundant in the donor sediments compared to the controls (Fig. 6a). Only eight were differentially abundant in both the donor and planted sediments compared to the controls, including the *Fusobacteriales*, *Lachnospirales*, *Campylobacterales*, *Thermomicrobiales*, *Planctomycetales*, the candidate order MidBa8 within the class *Polyangia*, the *Pedosphaerales*, and the candidate order PAUC26f within the class *Acidobacteriae* (Fig. 6b). The orders *Fibrobacterales*, *Aminicenantales*, and unclassified *Anaerolineae* had the highest positive LFC (>2), whereas *Cyanobacteriales* and *Synechococcales* (both *Cyanobacteriota*) had the highest negative LFC (< −2). For a comprehensive overview of all differentially abundant groups and statistics refer to Fig. 6 and Table S6.

**Figure 6:**
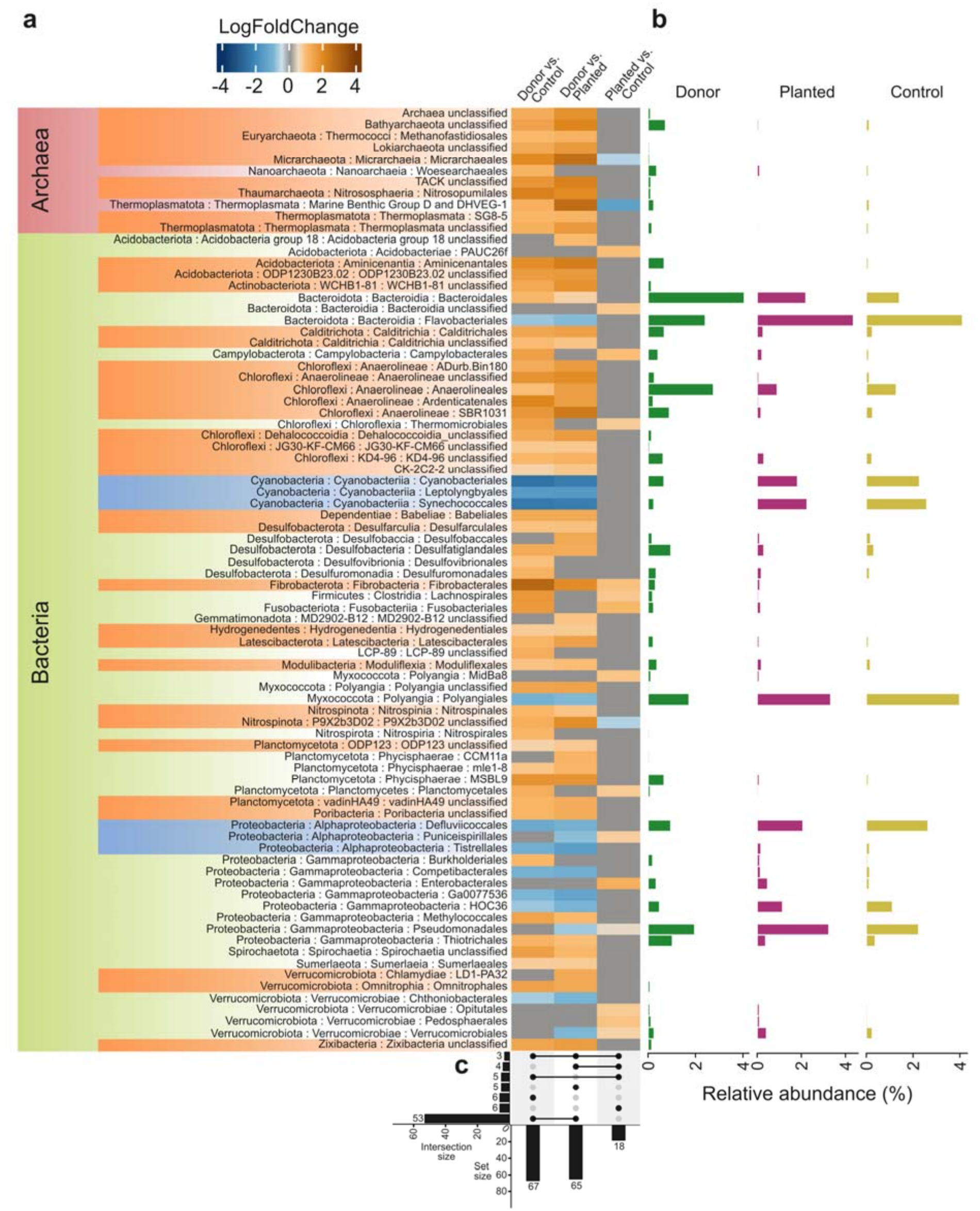
Differentially abundant prokaryotic orders between the different sites pooled over all locations. a) Heatmap showing Log fold change between the different sites. Positive Log fold change indicate groups that are more abundant in donor sediments as compared to planted or control sediments. Grey tiles indicate non-significant changes. For the donor and control sites, all time points were considered, for the planted sites only t12 and t24 were considered. Prokaryotic orders highlighted in blue and orange (left) indicate lineages that were also differentially abundant in donor sediments on class level. b) Bars show mean relative abundances of prokaryotic orders at the different sites. c) UpSet plot showing shared or exclusive differentially abundant orders between the sites.

Based on the amplicon results, 192 orders correlated significantly with *Zostera* eDNA abundances, of which the majority were weakly correlated (*r* = |0.2 - 0.4|). The strongest positive correlations were found for the *Fibrobacterales* (*r* = 0.6), *Bacteroidales* (*r* = 0.58), *Calditrichales* (*r* = 0.56), and unclassified *Anearolineae* (*r* = 0.55; Table S7).

Predicted degradation pathways including sugar and sugar-derivate degradation were more abundant among donor sediment communities (16 vs. 5; Fig. S4). Polysaccharide degradation and fermentative pathways were exclusively more abundant in donor meadow sediments (Fig. S4). For a complete overview refer to Table S8.

### Differentially abundant eukaryotic taxa (eDNA)

Thirty-six families were found to be differentially abundant between donor, planted, and control sediments. Of those, different diatoms and unicellular protists were more abundant in both the donor and the planted sediments (Fig. S5), while the flagellate *Petalomonadales* was less abundant in both donor and planted sediments compared to controls. Unclassified *Bacillariophyta* were also less abundant in sediments from the donor meadow, thus not indicating a significant increase of diatoms in general due to seagrass presence (Fig. S5). We found unclassified *Plasmodiophorida* (*p* ≤ 0.001, LFC ≥ 2), an order of endoparasitic slimemolds, unclassified *Phagomyxida* (*p* ≤ 0.04, LFC ≥ 1.4), and unclassified *Glomeromycetes* (*p* ≤ 0.002, LFC ≥ 1) among the six families significantly more abundant in the donor sediments. For a comprehensive overview of all differentially abundant eukaryotic families and statistics refer to Fig. S5 and Table S9.

## Discussion

The strong increase in shoot densities at all planted sites in the German Baltic Sea demonstrates that eelgrass transplantation successfully re-established aboveground meadow structure within two years, reaching from 73% (Kiel), over 70% (Gelting) to 47% (Maasholm) of donor shoot densities at different sampling time points. However, recovery trajectories differed markedly among locations. While planted plots converged toward donor-level shoot densities over time, and macrofaunal diversity was essentially re-established after 12 months, sediment prokaryotic communities did not recover towards a natural meadow composition within the same time frame. A qualitative similar pattern was observed at the independently restored Gåsö site six years after transplantation. Although different in geography, environmental conditions and sampling design, these observations suggest that delayed microbiome recovery may persist beyond the two year-monitoring period in the German restoration sites.

### Shoot density development rate was location-specific, but initially planted shoot densities did not influence development rate

The fastest and most homogeneous shoot density development was observed at Kiel, intermediate recovery at Gelting, and slower, more variable development at Maasholm. These differences likely reflect location-specific environmental conditions, particularly higher water clarity at Kiel compared to the other restoration sites (SM1). In contrast, initial planting density had no detectable effect on restoration trajectories, as shoot density development did not differ between the two planting treatments (8 and 16 shoots×m^−2^). This suggests that environmental conditions were more important for restoration success than the number of shoots initially transplanted. From an operational perspective, these results indicate that lower planting densities may achieve comparable long-term outcomes while reducing transplantation effort and donor material requirements

### Macrozoobenthos diversity recovers faster than the prokaryotic sediment communities in planted sites

The trajectories of recovery differed for the prokaryotic-, the eukaryotic eDNA-, and the macrozoobenthos communities. In contrast to our expectation, the macrozoobenthos recovered 17.5x faster in the planted sediments than the prokaryotic communities. Prokaryotic richness and evenness did not differ between sites, indicating that species turnover between sites was the dominating process.

The eukaryotic eDNA dataset was more variable, not showing consistent trends between locations. This is probably driven by a higher stochasticity in the eukaryotic eDNA dataset, as the random capture of metazoans skews the distribution of reads (Fig. S3b). Nonetheless, some interesting organisms were detected, for example we could corroborate that the putative parasitic *Phagomyxida-*clade is widespread in *Z. marina* habitats (Kolátková et al., 2023; Fig. S3 and S5), as well as unclassified *Oomycota* (Sullivan et al., 2018).

Macrozoobenthos richness increased over time in the planted plots towards donor meadow levels, indicating recolonization processes to be dominating, which even extended beyond the planted areas into unvegetated sediments. Such rapid recovery aligns with previous studies reporting fast macrofaunal responses following seagrass restoration (e.g. McSkimming et al., 2016; Sheridan, 2004; Sievers et al., 2025; Tanner et al., 2021). At the Kiel site, community composition and richness converged towards those of the donor meadow, consistent with reports that restored meadows can support communities comparable to natural meadows within two years of restoration (Sievers et al., 2025; Tanner et al., 2021). Despite revealing an overall increasing trend of faunal recolonization in Maasholm, the planted meadow exhibited lower taxa richness. This indicates location-specific factors influencing macrofaunal recolonization (Nordlund et al., 2024). For instance, Maasholm has experienced higher eutrophication levels in the past due to slower water circulations in the Schlei fjord (Schwarzer et al., 2019), which may favour taxa such as polychaete species (Sandonnini et al., 2021).

The faster arrival of mobile fauna supports earlier findings that dispersal ability plays a key role in early recolonization dynamics (Virnstein & Curran, 1986). At Kiel, sampling over the summer (t2 and t3) overlapped with a larval dispersal event of *Mytilus edulis,* resulting in high abundances in both the donor and the planted site (Carroll et al., 2012; Gagnon et al., 2023). These results highlight the strong influence of temporal variability during establishment of faunal communities that resemble those of natural meadows (Gagnon et al., 2023; Stoner, 1980).

Early work already suggested that seagrass meadows support a greater biodiversity compared to adjacent bare sediments (Orth et al., 1984). Interestingly, the sediment control in this study also followed patterns of macrozoobenthos taxa abundances similar to that of the planted site across the monitoring period. This supports the notion that biodiversity in seagrass compared to bare sediment habitats can be less distinct depending on site-specific traits (Barnes, 2022). One reason might be edge effects, that are known to support elevated faunal densities (Yarnall et al., 2022). Given that the control was sampled 10 metres away from the planted site, distribution of some fauna extending the seagrass edges might be possible. Especially mobile taxa, such as polychaetes, may frequently move between these habitats, creating a “biodiversity footprint” that may extend beyond physical boundaries of the meadow. These findings highlight the importance of considering different spatial scales when evaluating seagrass-associated macrofaunal communities (Bell et al., 2001; Boström et al., 2006; Yarnall et al., 2022). Further research should test the extend and persistence of such biodiversity footprints in restoration contexts, as well as their implications for ecosystem functioning, monitoring and conservation designs.

### Seagrass sediments favour anaerobic heterotrophs potentially able to degrade seagrass derived material

During the degradation of seagrass biomass, the labile dissolved organic carbon component that leaches out of the material is quickly degraded, but once the readily available compounds have been exhausted, the refractory carbon pool (structural carbohydrates such as lignin and cellulose) is degraded much slower (Trevathan-Tackett et al., 2020a). As oxygen is consumed within the first millimetres of sediment, those high molecular weight carbohydrates are usually hydrolysed extracellularly and degraded further by anaerobic fermentative organisms, processing them into low molecular weight molecules (Muyzer & Stams, 2008). As such, fermentative metabolism could be indicative of seagrass derived biomass in deeper sediment layers. Predicted pathways for sugar and sugar derivate degradation, polysaccharide degradation, and fermentation were significantly more abundant in communities from our donor meadow sediments, in line with metatranscriptome data showing fermentative pathways to be upregulated in seagrass vegetated sediments (Markovski et al., 2025). In our study, clades comprising obligate anaerobe, fermentative saccharolytic heterotrophs, such as the *Aminicenantales* (Kadnikov et al., 2019), *Anaerolineae* and other *Chloroflexi* (Yamada & Sekiguchi, 2018)*, Bacteroidales* (Pan et al., 2023), and *Calditrichales* (Bonch-Osmolovskaya & Kublanov, 2021) were significantly more abundant in donor meadow sediments, and have been described for other seagrass vegetated sediments (Sun et al., 2020; Xu et al., 2025). They have also been shown to become more abundant during the degradation of seagrass biomass (Iqbal et al., 2024; Trevathan-Tackett et al., 2017, 2020b), linking these functional groups of the sediment microbial communities to seagrass presence.

Shoot density recovery within 2 years did not lead to the above-mentioned prokaryotic groups becoming more abundant in planted sediments, implying that seagrass impact on sediment properties is lagging behind the recovery of meadow metrics and macrofaunal recovery. As restored meadows expand, increasing canopy development alters local hydrodynamic conditions, promoting sediment stabilisation and OM retention (Infantes et al., 2012), supported by the finer sediment fraction in surface sediments of the donor meadow in Kiel (Fig. S6 and Table S10), but the structural recovery does not necessarily imply recovery of benthic metabolism or carbon cycling, both of which are closely linked to sediment microbial processes (Kindeberg et al., 2024). This suggests that plant influence on below ground microbial communities is possibly mediated less by the formation of the root system, but rather indirectly by long term recalcitrant OM accumulation. While the Mediterranean seagrass species *Posidonia oceanica* actively deposits sugars into their substrates, Baltic Sea *Z. marina* does not (Sogin et al., 2022). The higher abundance of predicted sugar or sugar-derivate degradation pathways we found in the donor meadows is therefore more likely due to the degradation of seagrass biomass that is slowly being buried within deeper, anoxic sediment layers. More generally, changes in sediment microbial community composition have previously been linked to altered carbon cycling and blue carbon functioning in seagrass sediments (Egea et al., 2026), supporting the idea that delayed microbiome recovery may also imply delayed recovery of sediment ecosystem functions.

We detected 2 possible functional groups in our samples that could serve as indicators for successful restoration: the first group signalling an initial seagrass influence on bulk sediment communities of restored areas, consisting of anaerobic orders that can grow by degrading cellulose and cellulose containing plant material, such as the *Fusobacterales*, *Lachnospirales*, and *Fibrobacterales* (Spain et al., 2015; Woo & Hazen, 2018). These organisms might serve as early indicators of successful seagrass meadow re-establishment. Secondly, organisms representing putative fermentative saccharolytic heterotrophs may point to a signal of seagrass detritus in deeper sediments, and thus long-term meadow persistence and gradual recovery of sediment ecosystem functions, which can occur over multi-year to decadal timescales during transitions from bare sediment to eelgrass dominance (Greiner et al., 2013; McGlathery et al., 2012). This signal might still be detectable even if aboveground biomass vanishes. In the Gåsö controls, remnant *Zostera* eDNA made up to 51.4% of relative abundance (Fig. S7), indicating lost seagrass leaves a signal within sediments that can be detected via 18S sequencing, but also leaves an imprint on the prokaryotic assemblages, as donor and those control sediment communities overlapped. Clades within the second group can thus be indicators for both the return to full ecosystem functionality over prolonged periods of time independently of short-term meadow dynamics, as well as for extinct or degraded meadows (Markovski et al., 2022). As such, they can provide important information for restoration projects about suitable restoration sites and contribute to the assessment of ecosystem function recovery after restoration.

## Conclusion

After eelgrass transplantation, shoot density and macrofaunal biodiversity were quickly re-established, but prokaryotic biodiversity was not. This decoupling suggests that the recovery of belowground biological and biogeochemical processes lags behind visible meadow establishment and traditional biodiversity indicators and highlights the risk of overestimating restoration success when relying solely on vegetation-based indicators. Although seagrass densities and faunal diversity had recovered to an extent comparable to natural meadows after two years, the microbiota barely showed any signal of recovery, suggesting that a proportion of the ecosystem services that are mediated by microorganisms might not be re-established and that the restored areas have not fully recovered on ecosystem scale, as structural habitat complexity and benthic metabolic functioning may recover on different trajectories. We propose that it is not sufficient to monitor shoot densities and macrofaunal biodiversity when monitoring seagrass restoration projects, but that microbial communities should be included in evaluating restoration success.

## Acknowledgement

We are grateful to all the help from the field teams Miriam Merk, Philipp Schubert and SUBMARIS, Marvin Lehmann, and Philipp Suessle, as well as the lab teams Fabian Wendt, Ciara Fischer, Jakob Stuckey, Miriam Merk, Ainara Zander, Jule Wirries, Jana Silva Willim, Bettina Domeyer (grain size), Sven Petersen (grain size), Florian Evers, Juli Böhm, Emily Schmeling, Hannah Knappe, and Sabine Gronbach.

## Data availability

Shoot densities can be found on PANGAEA (O’Corcora et al., 2025): https://doi.pangaea.de/10.1594/PANGAEA.980692.

The raw sequences were deposited at EMBL ENA under study accession number PRJEB110833, samples ERS30902151-ERS30902830.

Details on the Swedish sites can be found in Gagnon et al., 2023.

## Author contributions

MMB, THBR, BS, MP, EI, TOC, ML, and KK conceived the ideas and designed methodology; KK, JS, ML, AB, TOC, EI, AS, and ET collected the data; KK, JS, TOC, and ML analysed the data; KK and MMB led the writing of the manuscript. All authors contributed critically to the drafts and gave final approval for publication.

