## Supplementary Figures for "Delayed recovery of microscopic biodiversity compared to macroscopic biodiversity in restored seagrass meadow sediments"

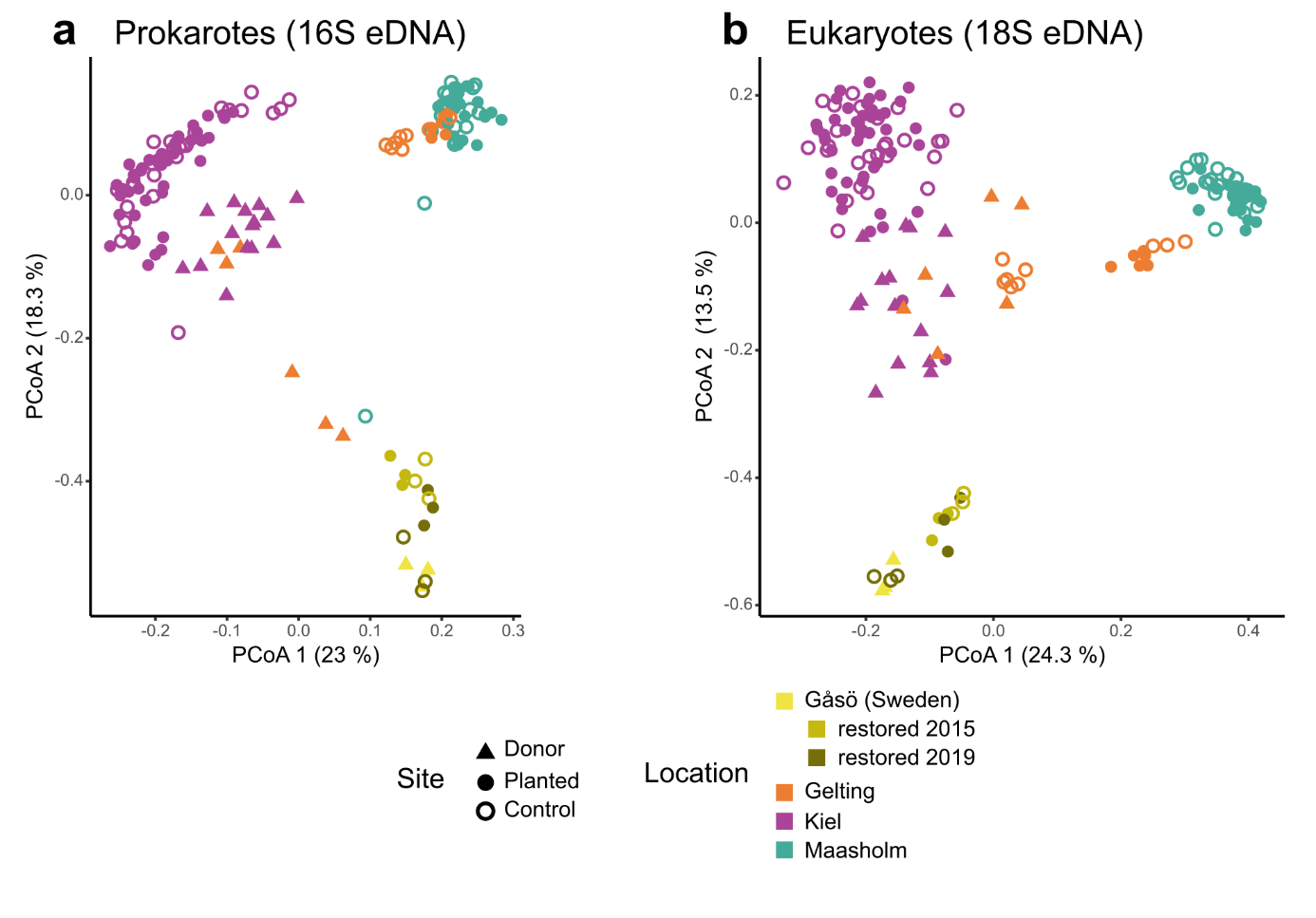

*Figure S1: PCoA of 16S eDNA (a) and 18S eDNA (b) sediment community composition of all samples, including all locations, sites, and time points. Ordination is based on Bray-Curtis dissimilarities. The Swedish west coast location (Gåsö), that had been planted in 2015 and 2019 is included. For 18S data*, *seagrass (*Embryophyta*) DNA was excluded.*

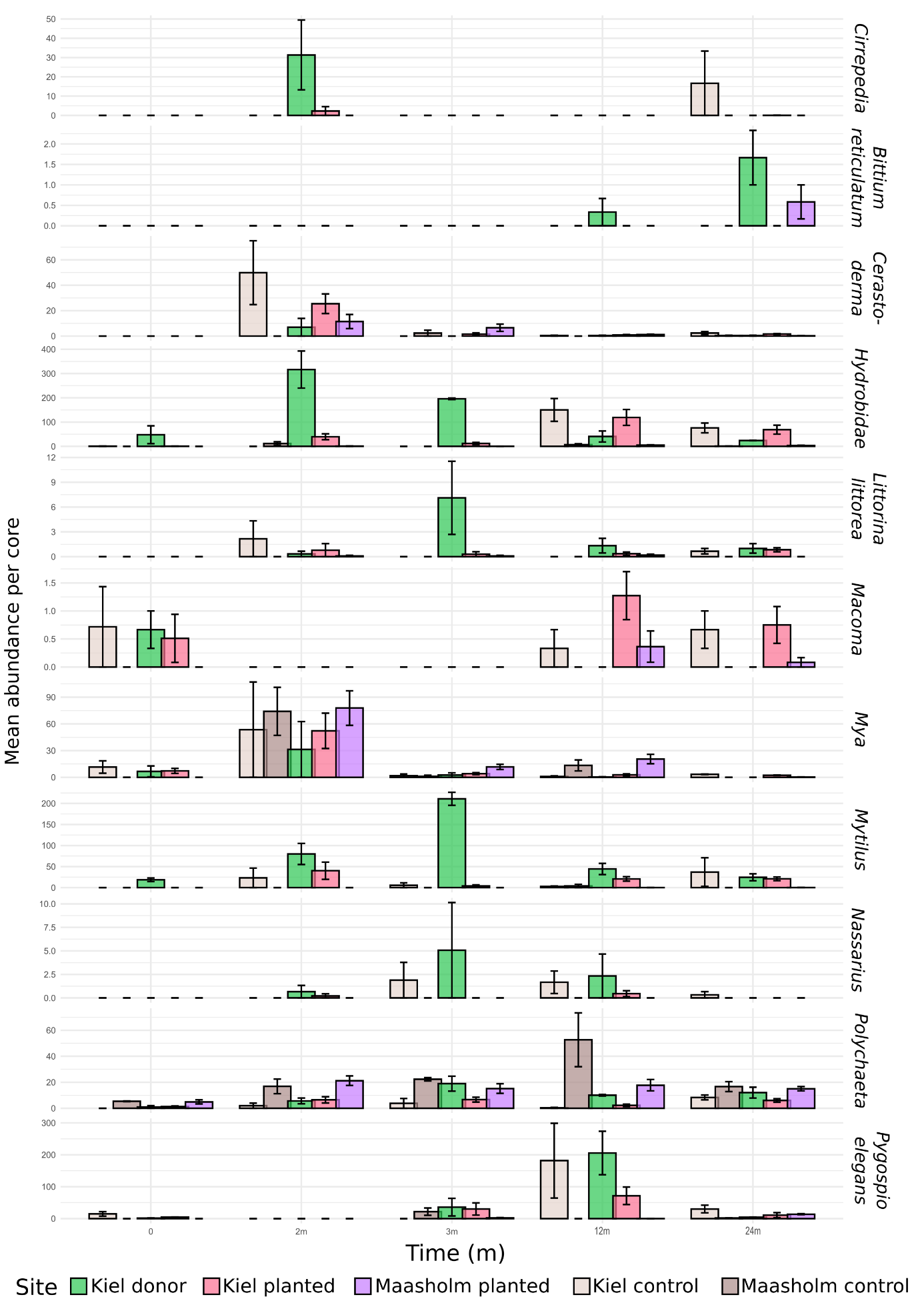

*Figure S2: Mean single taxa abundances found over the sampling period with error bars at: Donor eelgrass meadow Kiel (green), planted site Kiel (pink), bare control sediment Kiel (light brown), planted site Maasholm (purple), bare control sediment Maasholm (dark brown).*

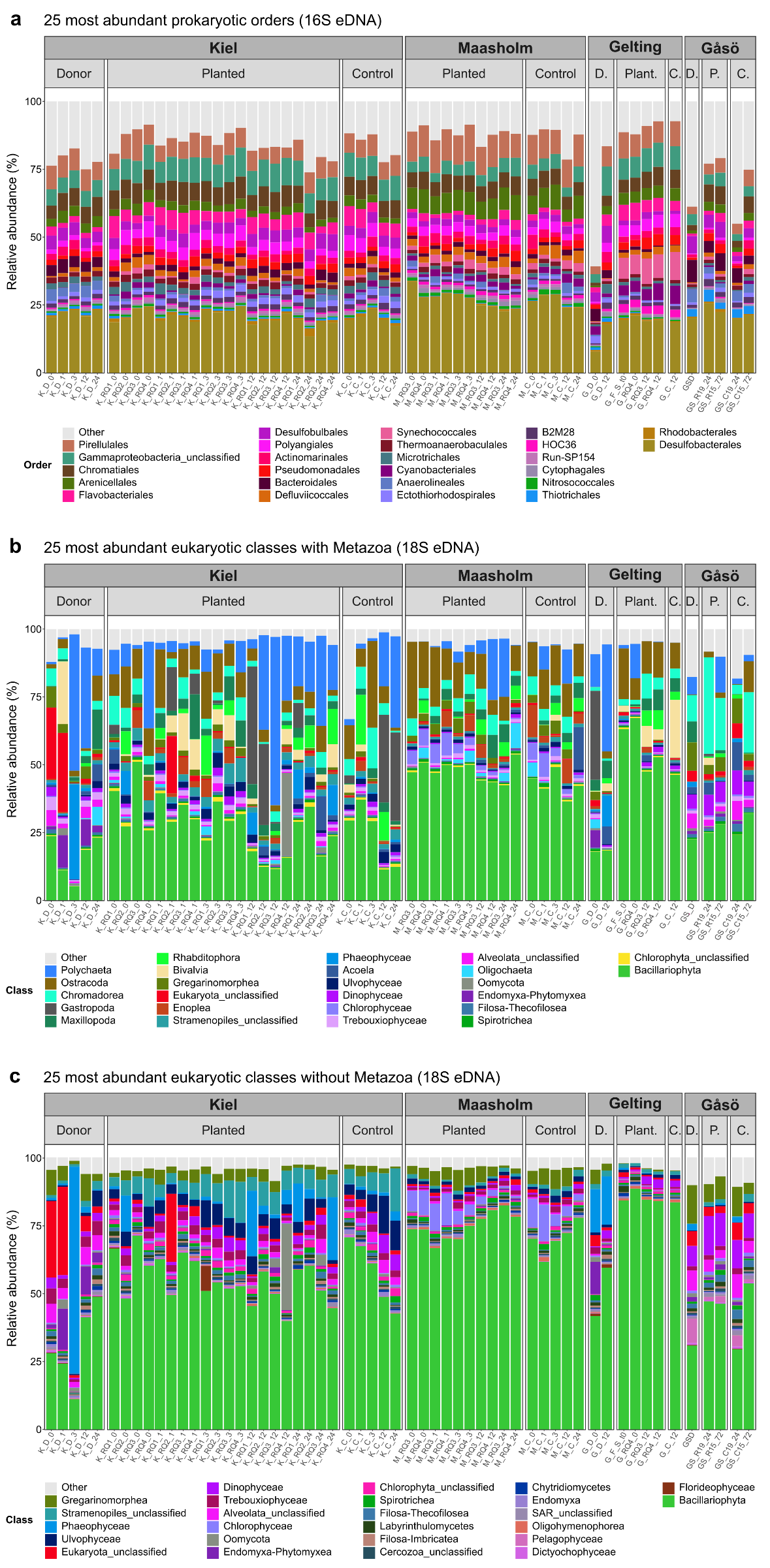
*Figure S3: Mean relative abundances (%) of a) top 25 prokaryotic orders (16S rRNA gene), b) top 25 eukaryotic classes excl.* Embryophyta*, and c) top 25 eukaryotic classes excl.* Embryophyta *&* Metazoa *in sediment samples (18S rRNA gene amplicon data). D. = Donor, P./Plant. = Planted, C. = Control.*

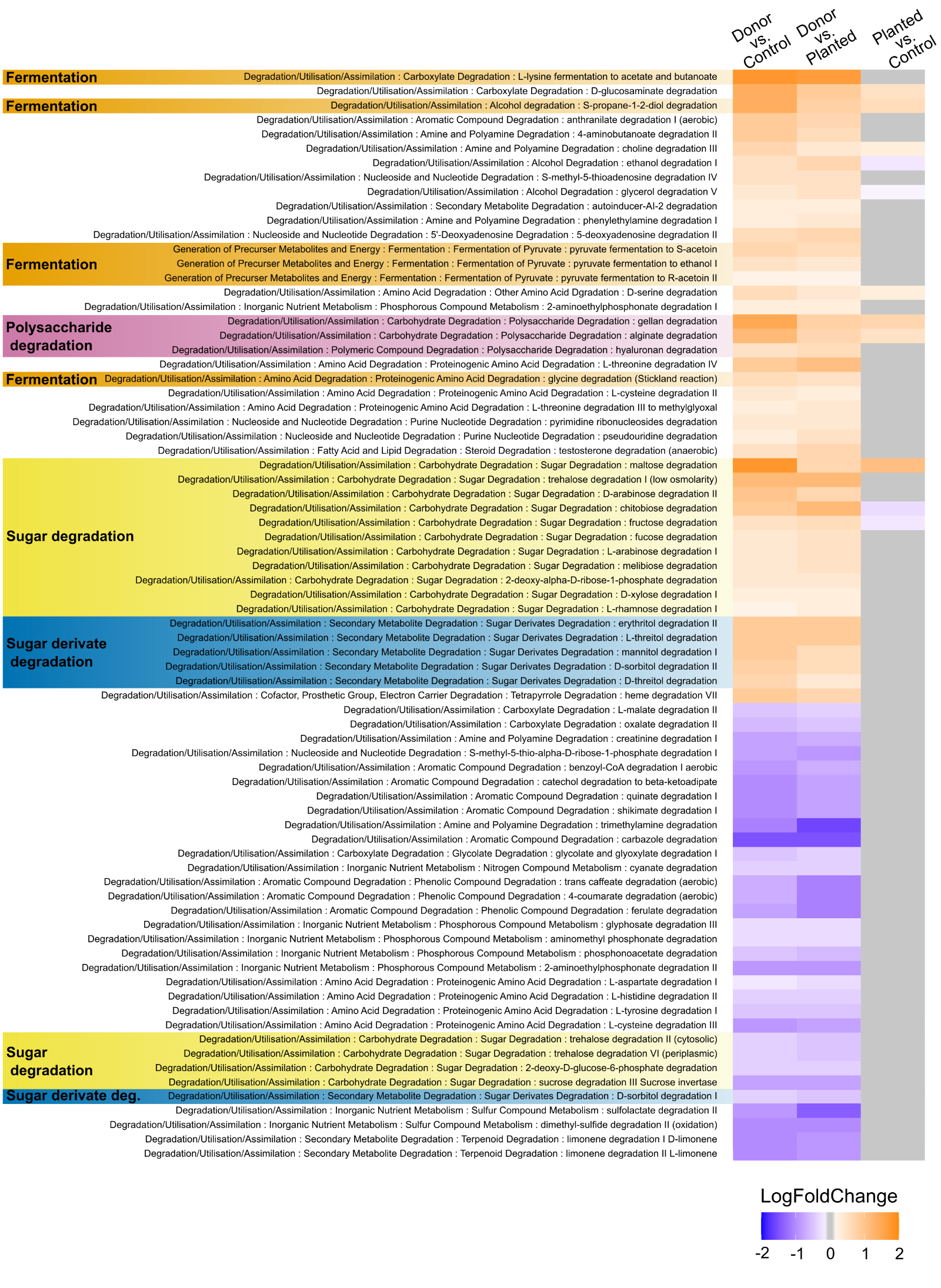
 *Figure S4: Predicted degradation pathways via PAPRICA in sediments which are differentially abundant between the sites.*

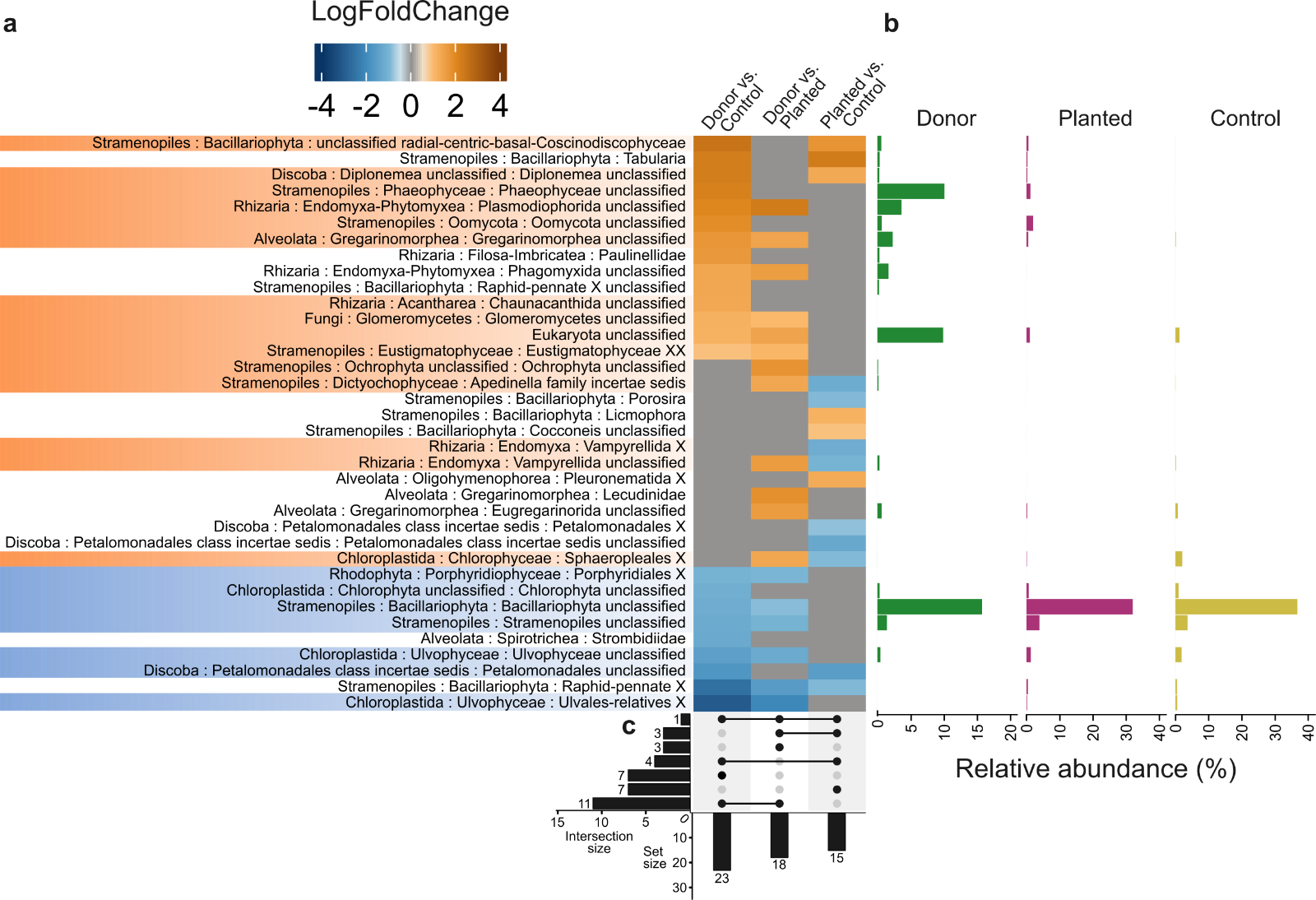

*Figure S5: Differentially abundant eukaryotic (18S eDNA) families between the different sites pooled over all locations (excluding* Embryophyta *&* Metazoa*). a) Heatmap showing Log-fold change between the different sites. Grey tiles indicate non-significant changes. For the donor and control sites, all time points were considered, for the planted sites only time points 12 and 24 months after transplantation were considered. Eukaryotic families highlighted in blue and orange (left) indicate lineages that were also differentially abundant in donor meadow sediments on order level. b) Bars show mean relative abundances of eukaryotic orders in the different sites. Note that the y-axis scale for the donor meadow is different. c) UpSet plot showing shared or exclusive differentially abundant orders between the comparisons.*

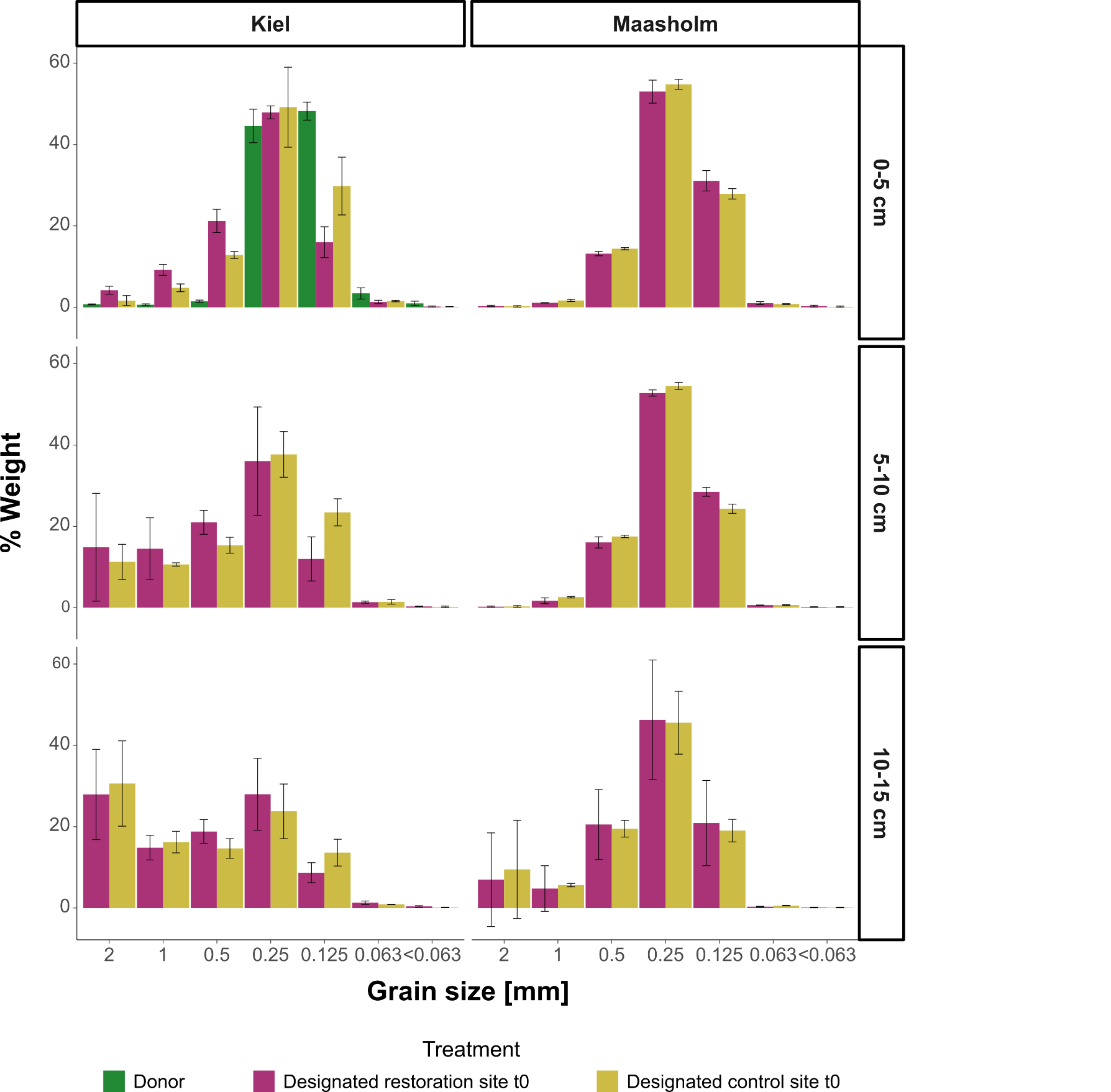

*Figure S6: Grain size distribution in the top 15 cm in Kiel and Maasholm, in % weight retained for each size fraction.*

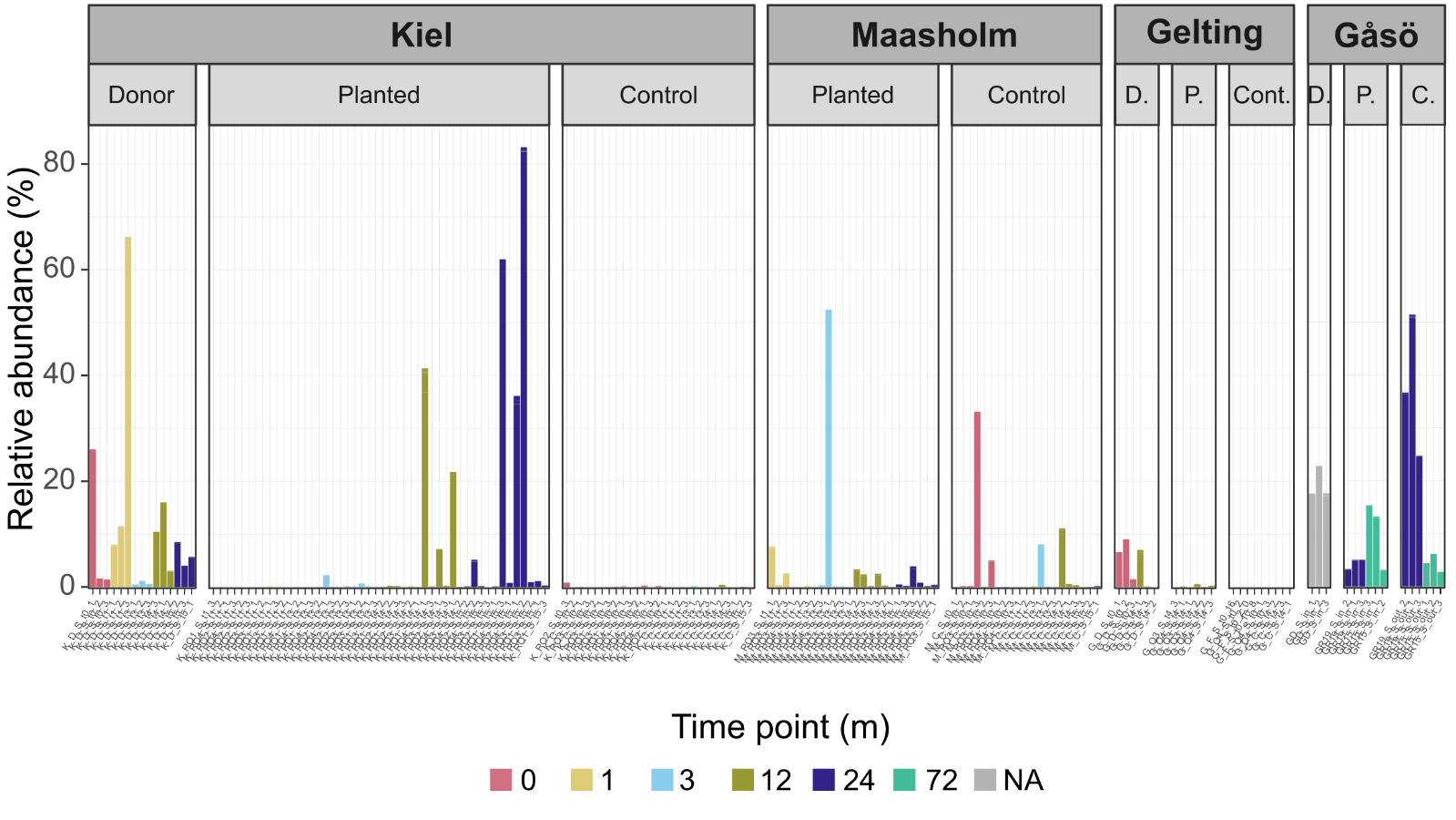

*Figure S7: Relative abundance of 18S* Zosteraceae *reads (*Zostera *eDNA abundance) in sediment samples from Germany (Kiel, Maasholm, and Gelting) and Sweden (Gåsö). D. = Donor, P. = Planted, Cont./C. = Control. Since all sites in Gåsö were sampled once in the summer 2021, time-after-transplantation variable is not applicable for the donor site.)*
