## Supplementary Material & Methods for "Delayed recovery of microscopic biodiversity compared to macroscopic biodiversity in restored seagrass meadow sediments"

**SM1: Overall site parameters during planting and over two years of monitoring**

Both the Kiel and Maasholm restoration sites are relatively wave sheltered (Dissanayake et al., 2024), but differ in their dominant environmental and anthropogenic influences, with Maasholm being more influenced by nutrient pollution. The Kiel site is located in the middle of the city of Kiel and is comparatively protected from wave exposure, although it is affected by periodic seiche-driven water level fluctuations. Mean significant wave heights derived from a high-resolution Baltic Sea wave model (WAM cycle 4.7; European Union-Copernicus Marine Service, 2017) for Kiel (2021-2023) were ≈ 0.105 m. The Maasholm site lies within an enclosed bay with generally low hydrodynamic energy, but is subject to episodic nutrient inputs from surrounding agricultural areas and fluctuations in salinity. Maasholm had harboured extensive seagrass meadows up until 3 m water depth until at least 2020, but experienced meadow loss prior to restoration for unknown reasons. Parameters are derived using the E.U. Copernicus Marine Service Information, namely the Baltic Sea Ocean Biogeochemistry Reanalysis and the Baltic Sea Ocean Colour, Bio-Geo-Chemical, L4, Daily Observation datasets (European Union-Copernicus Marine Service, 2021). In contrast to Kiel and Maasholm, Gelting Bay is more exposed to wave action due to its open orientation and predominant westerly winds (mean significant wave height ≈ 0.147 m with greater temporal variability).

Additionally, a location at the Swedish West coast (Gåsö; 58.233°N, 11.400°E), which had been re-planted in 2015 and 2019 using a similar restoration design was sampled for eDNA analysis in July 2021 to gain insight into the long-term development. Because the Gåsö samples were collected using a different sampling design and represent a geographically and temporal distinct restoration system, analyses were restricted to qualitative comparisons of community composition rather than direct temporal comparisons with the German restoration sites.

Hydrodynamic conditions were substantially stronger in the three months after restoration, according to the Copernicus Model at Gelting than at Kiel, with mean summer surface water velocities of approximately 0.014 m×s^-1^ (range 0.004–0.022 m×s^-1^) in Gelting compared to 0.005 m×s⁻¹ (range 0.0006–0.012 m×s^-1^) in Kiel (Koch, 2001). The water transparency in the 3 months after transplantation was markedly lower at Maasholm and Gelting than at Kiel, with mean suspended particulate matter, turbidity, and chlorophyll a concentration all substantially higher during summer months, suggesting reduced underwater light availability.

For an initial sediment grain size assessment of the sites planted in 2021, three cores (length 30 cm, internal diameter 5.5 cm) from each quadrat were taken by scuba divers hammering impact resistant PVC tubes into the sediment with a rubber mallet. Cores were capped and returned to shore upright, where they were stored upright in refrigerated conditions for analysis. Samples were split into 5 cm segments, visible organics removed, and sediments were oven dried at 60°C for a minimum of 48 hrs. Sediment fractions in 2 mm, 1 mm, 500 μm, 250 μm, 125 μm, 63 μm, and <63 μm size classes were determined to the nearest 0.01 g, after dry sieving with stainless steel Test Sieve ISO 3310-1 sieves and sieve shaker (Fritsch Analysette 3 Spartan Pulverisette 0) set to amplitude 2 mm for 15 min. The percent amount of each size class was calculated using the total sample weight obtained from the sum of each fraction.

Grain size distribution at the time of planting in the top 5 cm varied between donor, designated control, and designated restoration sites (Fig. S6). The donor site in Kiel had a higher fraction of fine sand (0.125 - 0.25 mm) compared to the restoration and control sites (higher fraction of medium sand), but was poorly sorted in comparison to the moderately sorted restoration and well sorted control sites (Table S10). No data for the donor site was collected for depth >5 cm, but the dominant grain size fractions increased in size at the Kiel restoration and control sites with depth (Fig. S6, Table S10).

**SM2: Planting and sediment sampling for eDNA and macrozoobenthos analysis**

Shoots were harvested from a healthy donor meadow by scuba divers, sorted to include only vegetative shoots with at least one intact root bundle, kept in natural seawater and transplanted within 24 h. At the restoration sites, shoots were planted in four 16×16 m quadrats with a chequerboard pattern (every second m^2^ planted).

Sediments were sampled by scuba divers using acrylic glass tubes as sediment corers (Length 20 cm, Ø 10 cm). A maximum of 15 cm of sediment were cored, yielding a total of roughly 1,200 cm³ of sediment. The entire sediment cores were placed into plastic bags underwater. This sampling method favoured the collection of mussels and polychaetes, while it still captured seagrass leaves and smaller mobile grazers. On shore, the corers were removed from the plastic bags and the sediment was left to settle. The overlying water was then removed, and sediment bags were kept on ice and transported to the laboratory. There, sediments were mixed, and a sub-sample of 2 mL was transferred into 15 mL reaction tubes pre-filled with 10 mL DNA conservation buffer (6.16 M (NH_4_)_2_ SO_4_, 0.025 M EDTA, 0.025 M sodium citrate) for eDNA analysis. Sediments were processed within 8 h of sampling and the conserved samples were stored at 4 °C until DNA extraction (<6 months). The remaining sediment was stored at −30°C until further analysis of macrofaunal diversity.

At Gasö sediments within and outside the eelgrass meadows (planted in 2015 & 2019, and within the donor meadow as reference) were taken using a 50 mL sterile plastic centrifugation tube as a mini sediment corer, collecting the upper 10 cm of sediment (~70 cm³ sediment). The sediment was mixed and handled as described above.

**SM3: DNA isolation, sequencing, and sequence processing for eDNA analysis**

DNA was extracted using the DNeasy PowerSoil Pro Kit (Qiagen, Hilden, Germany), with the following pre-processing and modifications: Sediments were first centrifuged for 10 min at 10,000 g and the DNA conservation buffer decanted, sediment was transferred to another tube containing PBS-buffer for rinsing, and then again centrifuged for 15 min at 15,000 g and the buffer decanted. Then, ~250 mg of sediment was transferred to the kit’s bead-beating tube. Cells were dislodged by sonication in an ice-cold water bath (2×7 min) and then disrupted via mechanical bead-beating in a FastPrep 24 5G (MP Biomedicals) for 30 s at 4 m×s^-1^ + 45 s at 5 m×s^-1^. After this procedure, the kit instructions were followed and DNA was eluted in 50 µL Tris(hydroxymethyl)aminomethane buffer (TRIS-buffer) and kept at −20 °C for short term, and −70 °C for long term storage. Nine blank extractions were carried out along the process to serve as controls.

Composition of eDNA communities was determined with Illumina amplicon sequencing, using the 16S rRNA gene primer pair 515YF (5’-GTGYCAGCMGCCGCGGTAA-3’) and B806R (5’-GGACTACNVGGGTWTCTAAT-3’; (Walters et al., 2015) for the prokaryotic and the 18S rRNA gene primer pair 1183F (5’-AATTTGACTCAACRCGGG-3’) and 1443R (5’-GRGCATCACAGACCTG-3’; (Hadziavdic et al., 2014; Ray et al., 2016) for the eukaryotic communities

The raw reads were quality filtered and processed using the DADA2-pipeline in R (Callahan et al., 2016) separated by sequencing job. The ‚filterAndTrim‘-function was used with following settings: minLen = 175, maxN = 0, maxEE = c(2,2), truncQ = 2, rm.phix = TRUE. Reads were truncated where mean quality values fell below 30, which resulted in different truncLen-settings for different sequencing runs (run 1: truncLen=c(230,225), run 2: truncLen=c(220,220), run 3: truncLen=c(230,240); Table S1). After learning the error rates, sequences were de-noised, clustered into Amplicon Sequence Variants (ASVs), the datasets from different runs were merged, and checked for chimeras. The resulting ASVs were classified using crest4 (Lanzén et al., 2012) against the crest4 custom build-in database ‘silvamod138’, which is based on the SILVA NR SSU Ref v. 138 (Quast et al., 2013; Yilmaz et al., 2014) and the PR2 v. 4.13 databases (Guillou et al., 2013).

Unless otherwise stated, ASVs classified as Chloroplasts, Mitochondria, or unclassified ASVs were removed from the 16S dataset prior to further analysis. Unclassified sequences, and eelgrass reads (*Embryophyta*) were removed from the 18S dataset. Finally, samples with less than 5,000 reads (16S), and less than 1,000 reads (18S) were excluded from further analyses, as well as one 16S sample (control sediment at t0 from Maasholm), that appeared to be outliers in a Principal Coordinate Analysis (PCoA) based on Bray-Curtis dissimilarities. The final quality filtered ASV table was used to calculate relative abundances ([ASV read count/sample library size]*100), and unless otherwise stated, relative abundances were used in the analyses. Mean abundances per replicate were calculated for the top 25 orders for prokaryotes and on class-level for Eukaryotes.

**SM4: Planting density effect on density development model**

Shoot density development was analysed using a linear mixed-effects model fitted by restricted maximum likelihood (REML):

Log_10_ (shoot density + 1) ~ time × planting density × location + (1 | location:treatment)

where time represents time-since-transplantation (months), planting density represents the initial planting treatment, and location represents the restoration site. Quadrat identity (treatment) nested within location was included as a random intercept to account for repeated measurements through time. Degrees of freedom and *p*-values were estimated using Satterthwaite’s approximation.

Model assumptions were met according to simulation-based residual diagnostics (DHARMa), with no evidence of non-uniform residuals (Kolmogorov–Smirnov test: D = 0.034, *p* = 0.692), overdispersion (dispersion = 0.966, *p* = 0.604), or excess outliers (*p* = 1.000). Residual diagnostics indicated no significant deviations from model assumptions, including residual uniformity, dispersion, or outlier frequency (Table S3).

**SM5: Biodiversity analysis**

Macrozoobenthos taxa counts and ASV abundances resulting from eDNA analysis and were subjected to the same analyses of alpha and beta diversity in order to ensure comparability.

We calculated mean ASV richness (S) and Pielou's Evenness (J) on the read-based dataset that had been iteratively rarefied (100×; Zha et al., 2016) to the smallest library size (5,473 for 16S data; 1,034 for 18S data). Alpha diversity of the macrozoobenthos community at Kiel and Maasholm was analysed accordingly, whereas Gelting lacked a sufficient number of samples and time points to allow the detection of site-specific trends. Residuals of the macrozoobenthos data were tested for normal distribution and a test for homogeneity of variance was conducted. As assumptions of normality were not met, evenness was analysed using a non-parametric Kruskal-Wallis test followed by Dunn’s post hoc test with Benjamini-Hochberg correction. Taxa richness, which met parametric assumptions, was analysed using ANOVA followed by a Tukey post-hoc test. Beta diversity was calculated as Bray-Curtis dissimilarities.

To test for significant differences in the macrozoobenthos community composition among sites and sampling time points, a permutational analysis of variance (PERMANOVA; Anderson, 2001; ‘adonis2’-function in vegan) was conducted using Bray-Curtis dissimilarities. Significant effects were further explored using pairwise PERMANOVAs based on Bray-Curtis dissimilarities, with *p*-values adjusted for multiple comparisons using the Benjamini-Hochberg correction.

To analyse how the sediment community composition obtained via eDNA, as well as macrozoobenthos communities responded to seagrass transplantation, a PCoA was performed on all sediment samples, which revealed strong location effects. Therefore, to test whether site (“*donor*” vs. “*planted*” vs. “*control*”) and time point were influencing microbial communities, a PERMANOVA was calculated for each location separately using a time series permutation scheme with sample quadrats as strata. If significant, pairwise PERMANOVAs were calculated between each site. For comparisons including the planted sites (global and pairwise tests), time point t0 was excluded because we were only interested in how seagrass growth would influence sediment communities and to keep a balanced design. Contribution of variables to explaining variation in community composition was calculated using the ‘varpart’-function of the vegan-package (Oksanen et al., 2025). For Gelting, no pairwise comparisons were performed, and for Gåsö, the variable time point was not included, since we did not have a continuous sampling scheme here. To account for homogeneity of multivariate dispersion (dispersion effect), a PERMDISP (Anderson, 2006) was run for each comparison and variable using the ‘betadisper’-function. Obtained *p*-values were adjusted for multiple comparisons using the ‘p.adjust’–function and the Benjamini-Hochberg method.

We further tested the correlation between prokaryotes and eelgrass presence by calculating Pearson’s correlation coefficients between the Hellinger transformed abundances of prokaryotic orders with *Zosteraceae* abundance, tested for significance using the ‘rcorr’-function (Harrell, 2023), and *p*-values were adjusted as described above.
