## Supplementary Table 3 for "Delayed recovery of microscopic biodiversity compared to macroscopic biodiversity in restored seagrass meadow sediments"

*Table S3. Results of the linear mixed-effects model testing the effects of time since transplantation (duration), initial planting density and restoration site on log-transformed shoot density. The model included quadrat identity nested within restoration site as a random variable.*

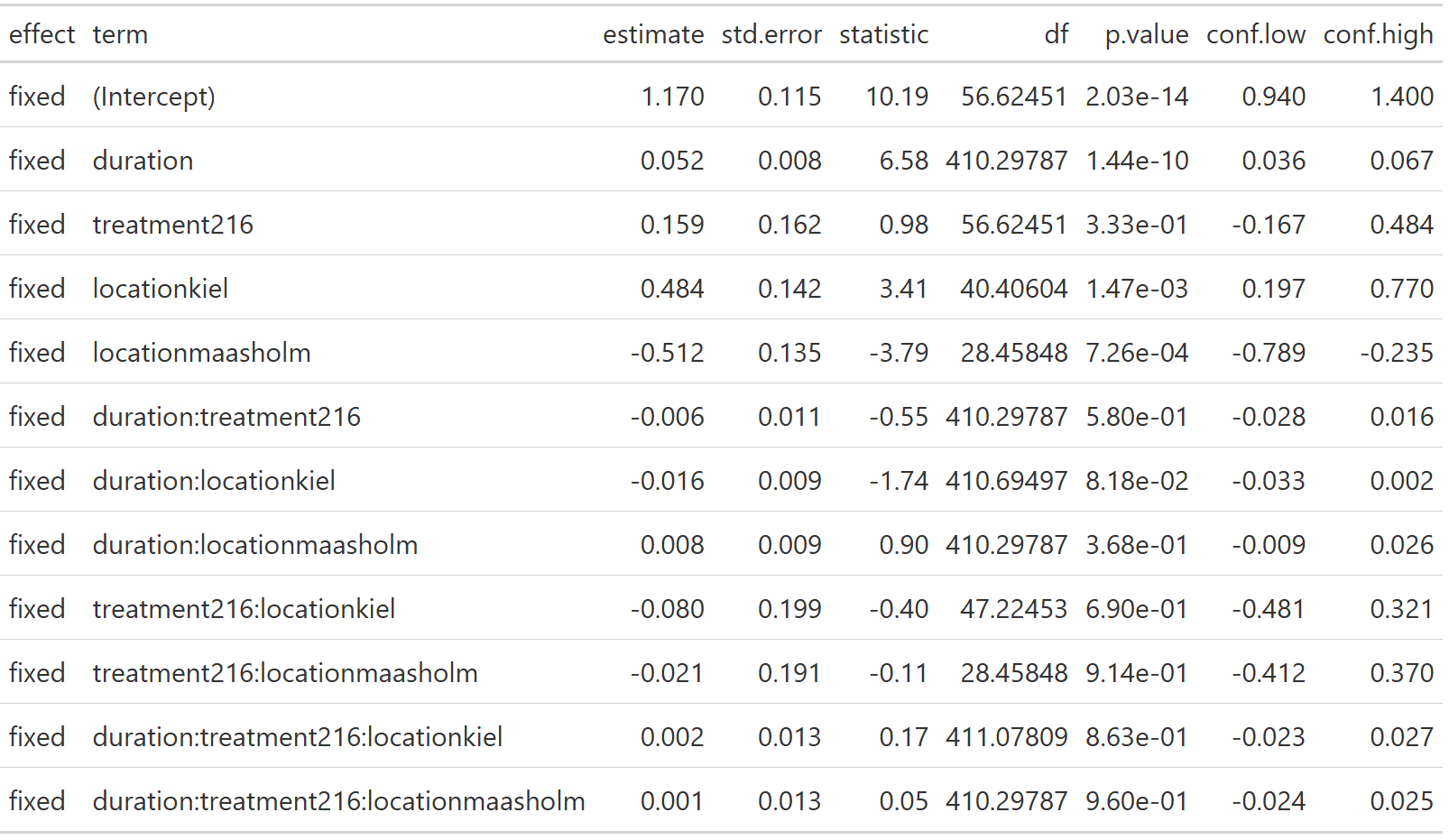
